# Cross-technology agreement contrasts with limited cross-cohort generalization in pancreatic cancer microbiome studies

**DOI:** 10.64898/2026.12.11.773177

**Authors:** Konrad Podsiadło, Mariusz Kaczmarczyk, Danuta Cembrowska-Lech, Karolina Skonieczna-Żydecka, Wojciech Marlicz, Igor Łoniewski

## Abstract

Pancreatic cancer has a poor prognosis and no validated screening biomarker. Salivary and fecal microbiome signatures have been proposed as non-invasive alternatives, but reported associations vary across studies, and taxon- and sample-level cross-technology concordance remains unquantified in pancreatic cancer. We reprocessed public 16S and shotgun metagenomic datasets comparing pancreatic cancer patients with non-cancer controls across eleven studies, assessing cross-cohort generalization, cross-technology replication, and same-sample concordance. Here, we show that cross-cohort classification generalizes better for feces than saliva in both technologies, including within patients sampled at both sites; that *Faecalibacterium* depletion (all eight fecal cohort-technology datasets) and *Streptococcus*/*Veillonella* enrichment (seven of eight) are directionally consistent; and that 16S and shotgun profiles of the same specimen agree strongly. From an identical training set, crossing a sequencing technology cost about a third as much classification performance as crossing a cohort, so cohort-level validation matters more than the choice of technology.

## Introduction

Pancreatic ductal adenocarcinoma (PDAC), which accounts for more than 90% of pancreatic cancers^1^, remains one of the most lethal solid malignancies worldwide^2,3^. In 2024, pancreatic cancer accounted for 531,318 new cases and 490,786 deaths globally, a mortality share far above its incidence share^2^. The poor prognosis is driven largely by aggressive tumor biology and late presentation, as many patients are diagnosed only after locally advanced or metastatic spread ^3^. Routine screening is not recommended for asymptomatic adults, and no validated biomarker is suitable for population-level early diagnosis^4^. Carbohydrate antigen 19-9 (CA19-9) is the most widely used serum biomarker, but its sensitivity, specificity and positive predictive value are too limited for screening^5^.

Microbiome-based biomarkers are biologically plausible in PDAC, because oral, gut and intrapancreatic microbial communities may contribute to carcinogenesis through immune modulation, chronic inflammatory signaling, altered metabolite exposure and impaired epithelial barrier function^6–8^. Saliva and stool are non-invasive specimens^6^, saliva being the easier to collect^9^, and both were profiled in the multinational cohorts of Nagata et al.^10^ and Kartal et al.^11^. Studies have reported oral and fecal microbiota differences between patients with PDAC and controls: in a prospective study of pre-diagnostic oral-wash samples, carriage of *Porphyromonas gingivalis* and *Aggregatibacter actinomycetemcomitans*, but not overall community composition, was associated with later pancreatic cancer^12^. Salivary profiles distinguished patients from controls within single cohorts^9,10^, although salivary classifiers performed poorly in Kartal et al. (area under the receiver operating characteristic curve, ROC-AUC, 0.48) and between the cohorts of Nagata et al. (ROC-AUC 0.48 to 0.64)^10,11^; and fecal metagenomic and amplicon-based classifiers separate PDAC from healthy controls or other pancreatic conditions, the strongest of them validated externally across European and Asian cohorts^10,11^. Yet the taxa reported as biomarkers, the magnitude of the associations and the diagnostic performance of the models vary substantially between studies, so the field remains promising but unsettled ^9–11,13^.

The central challenge is therefore no longer to generate more cohort-specific signatures but to identify biomarkers that remain reproducible across independent studies^6,13–15^. Reported signatures come from cohorts that differ in geography, specimen, sequencing technology, laboratory workflow, bioinformatic processing and comparator definition, as the cohorts analyzed here do (Table 1), and the choice of DNA extraction protocol alone can be the largest source of technical variation in metagenomic results^16^. Case-control comparisons are additionally vulnerable to confounding by host and lifestyle variables^14^, and inconsistent methodological reporting limits cross-study comparison^17^. Nominal data availability does not guarantee reusability either: surveys of archived sequence data found inaccessible files, formatting and labeling faults and inconsistently reported metadata that obstruct secondary analysis^18,19^, and best-practice guidance notes the effort that complete deposition requires^20^. For PDAC, where validation depends on reliable case-control labels and interpretable raw data, progress is therefore likely to depend on harmonized reprocessing from raw data^21^ and cross-cohort validation designed to address between-study heterogeneity^15^.

**Table 1.** 16S rRNA and shotgun metagenomic (WGS) BioProjects included in downstream analysis, with the source publication for each cohort. Design gives each dataset’s role: cross-cohort LOPO classifier training and testing, PDAC-only transportability assessment, or, for the two smallest saliva cohorts, an additional within-cohort repeated k-fold analysis. N and the case/control split are this study’s harmonized analytic counts; the footnotes explain every difference from the deposited run count. Case definitions are not uniform across cohorts and are given per cohort in the Supplementary Information; following the source studies, all cases are referred to as PDAC in the text (Methods). ^a)^ Nagata: saliva 16S, 12 of 281 denoised samples had fewer than 8,500 non-chimeric reads; feces WGS, 8 of 278 deposited runs were dropped in KneadData/HUMAnN quality control. ^b)^ Sun: 37 samples are deposited in three groups; the benign-pancreatic-disease arm (17) is not used in this case-control analysis. ^c)^ Kartal (Spain): a chronic-pancreatitis arm of the source cohort is not used here. 16S, samples with fewer than 8,500 non-chimeric reads were excluded (11 feces, 17 saliva). Feces WGS, 13 of the 120 deposited runs repeat a patient already present and were removed. Saliva WGS, of 91 deposited runs 4 failed quality control and 3 repeat a patient. ^d)^ Chung: the BioProject is shared with del Castillo et al.; the saliva runs of the 35 patients coded C25.x in the International Classification of Diseases, 10th revision (ICD-10) were used, less one repeat run and one patient coded C25.4 (endocrine pancreas), leaving 34 runs from 34 patients. ^e)^ Zhao: the source study’s healthy-control data come from an unrelated deposit (SRP150089) and are not used here, so this cohort contributes only to the transportability assessment. ^f)^ Matsukawa: 24 PDAC and 18 control feces runs are deposited; the five single-end control runs were not processed, so that all processed runs are paired-end. ^g)^ Vilà-Quintana: saliva WGS, 32 samples are deposited; one control sample (SRR32675069) failed at HUMAnN annotation.

| **Author** | **BioProject** | **Material** | **Design** | **N** | **Cases / Controls** | **Ref.** |
|---|---|---|---|---|---|---|
| Nagata | PRJNA832909 | Saliva (16S) | Case-control (LOPO) | 269<sup>a</sup> | 44 cases + 225 controls | 10 |
| Nagata | PRJNA832909 | Feces (16S) | Case-control (LOPO) | 277 | 43 cases + 234 controls | 10 |
| Tan | PRJNA804264 | Saliva (16S) | PDAC-only (transportability) | 21 | 21 cases (no control arm) | 24 |
| Sun | PRJNA595787 | Saliva (16S) | Case-control (LOPO) + within-cohort | 20<sup>b</sup> | 10 cases + 10 controls | 25 |
| Vogtmann | PRJNA549488 | Saliva (16S) | Case-control (LOPO) | 558 | 273 cases + 285 controls | 26 |
| Kartal (Spain) | PRJEB38625 | Feces (16S) | Case-control (LOPO) | 89<sup>c</sup> | 45 cases + 44 controls | 11 |
| Kartal (Spain) | PRJEB38625 | Saliva (16S) | Case-control (LOPO) + within-cohort | 17<sup>c</sup> | 12 cases + 5 controls | 11 |
| Chung | PRJNA558364 | Saliva (16S) | PDAC-only (transportability) | 34<sup>d</sup> | 34 cases (no control arm) | 27 |
| Sawada | PRJDB20380 | Feces (16S) | PDAC-only (transportability) | 161 | 161 cases (no control arm) | 28 |
| Lin | PRJCA048710 | Feces (16S) | Case-control (LOPO) | 35 | 26 cases + 9 controls | 29 |
| Zhao | PRJNA1029515 | Feces (16S) | PDAC-only (transportability) | 29<sup>e</sup> | 29 cases (no control arm) | 30 |
| Kartal (Spain) | PRJEB38625 | Feces (WGS) | Case-control (LOPO) | 107<sup>c</sup> | 57 cases + 50 controls | 11 |
| Kartal (Germany) | PRJEB42013 | Feces (WGS) | Case-control (LOPO) | 76 | 44 cases + 32 controls | 11 |
| Matsukawa | PRJNA665854 | Feces (WGS) | Case-control (LOPO) | 37<sup>f</sup> | 24 cases + 13 controls | 31 |
| Nagata | PRJNA832909 | Feces (WGS) | Case-control (LOPO) | 270<sup>a</sup> | 41 cases + 229 controls | 10 |
| Vilà-Quintana | PRJNA1083602 | Feces (WGS) | Case-control (LOPO) | 29 | 11 cases + 18 controls | 32 |
| Kartal (Spain) | PRJEB38625 | Saliva (WGS) | Case-control (LOPO) | 84<sup>c</sup> | 40 cases + 44 controls | 11 |
| Nagata | PRJNA832909 | Saliva (WGS) | Case-control (LOPO) | 282 | 47 cases + 235 controls | 10 |
| Vilà-Quintana | PRJNA1083779 | Saliva (WGS) | Case-control (LOPO) | 31<sup>g</sup> | 11 cases + 20 controls | 32 |
| Matsukawa | PRJNA665854 | Saliva (WGS) | PDAC-only (transportability) | 15 | 15 cases (no control arm) | 31 |

A further, so far unaddressed, source of non-reproducibility is the sequencing technology itself. 16S rRNA gene sequencing is valued for its low cost and broad historical availability, whereas shotgun metagenomics offers higher taxonomic and functional resolution, may detect low-abundance taxa better^22^ and, at shallow depth, produced lower technical variation than 16S sequencing in one comparison^23^. The two also differ in which taxa they can name, so a signal reported with one cannot be assumed to hold when the same body site is re-examined with the other. In colorectal cancer, a harmonized meta-analysis found that genus-level signatures agree between 16S and shotgun datasets at the level of pooled studies^21^. To our knowledge, no PDAC study has formally quantified taxon-level effect concordance and same-sample abundance concordance between 16S and shotgun data. Nagata et al.^10^ sequenced both technologies on the same samples but reported the 16S data only as supporting validation of their shotgun findings and did not compare the two profiles taxon by taxon. Establishing this concordance is a necessary complement to cross-cohort validation for any candidate signature intended for clinical translation.

We therefore curated publicly available salivary and fecal PDAC microbiome datasets, reprocessed the eligible 16S rRNA gene and shotgun metagenomic data in a harmonized framework, and tested every taxon and pathway passing a data-driven prevalence filter rather than a pre-selected literature list. This lets us determine which signals remain reproducible across studies, sample types and sequencing technologies, and which more likely reflect cohort-specific or technical effects. Here, we show that fecal signatures transfer across independently recruited cohorts substantially better than salivary ones in both technologies; that *Faecalibacterium* depletion and *Streptococcus* and *Veillonella* enrichment replicate across technologies, whereas no salivary taxon meets the same criterion; and that 16S and shotgun profiles of the same specimen agree strongly (median Spearman ρ 0.77–0.85), placing the reproducibility problem in heterogeneity between cohorts rather than in the choice of sequencing technology. The aim is to clarify which previously reported associations are robust candidates for future validation, not to propose new biomarkers.

## Results

### Study selection

Of 66 candidate studies assessed, 53 were excluded at screening (sequence data not accessible, n = 22; unusable case/control metadata, no usable control group in the deposited data, or samples from treated patients, n = 10; insufficient standalone sample size, n = 2; wrong source organism, body site or taxonomic domain, n = 11; not an eligible primary 16S/shotgun sequencing dataset, n = 8). The remaining thirteen candidates entered sequence processing, and eleven met inclusion criteria and were carried forward (Table 1; LOPO, leave-one-project-out cross-validation). Two further candidates were excluded after processing, on the label-verifiability and batch-confounding grounds described in Methods; neither exclusion was motivated by its effect on downstream results, and both effects are reported below as sensitivity analyses. Twenty study-by-body-site datasets (11 with 16S rRNA gene data, 9 with shotgun metagenomic data, abbreviated WGS) reached downstream analysis.

### Cross-cohort classification of 16S saliva and feces

Across all feature blocks, cross-cohort classification of the four 16S saliva case-control cohorts was weak (mean Random Forest LOPO ROC-AUC 0.52 to 0.63), whereas classification of the three 16S fecal cohorts was consistently stronger (taxa ROC-AUC 0.81; Supplementary Table 1). Per-fold taxa-block ROC-AUC ranged from 0.50 to 0.92 across the four held-out saliva cohorts: three of the four scored at or below 0.60, and the highest (Sun, 0.92) came from this analysis’s smallest saliva cohort (n = 20), so the saliva mean is not representative of uniformly moderate performance. All three held-out fecal folds individually exceeded ROC-AUC 0.70 for taxa (0.71–0.97; Figure 1), a materially more consistent pattern. Individual folds are imprecise, and quantifying that sharpens the contrast: of the 45 held-out folds across all four leave-one-project-out analyses, 19 of 24 fecal folds have a 95% confidence interval for ROC-AUC that excludes 0.5, against 3 of 21 salivary folds, two of which are Sun (Supplementary Table 2). Given only three to four folds per body site we do not test the saliva-versus-feces difference across cohorts, and treat these point estimates as indicative; a within-patient test of the same contrast is reported below. L1-logistic regression did not show a uniform saliva-feces gap: feces outperformed saliva for the taxa and combined blocks, consistent with the Random Forest direction, but saliva slightly outperformed feces for pathways, the one block where the two body sites’ ranking reversed (Supplementary Table 1). Stratifying saliva cohorts by amplicon variable region did not improve generalization, indicating that region alone does not explain the gap. The genera with the highest mean absolute SHapley Additive exPlanations (SHAP) values in the final Random Forest models were *Neisseria*, *Scardovia* and *Lachnoanaerobaculum* in saliva and *Veillonella*, *Fusicatenibacter* and *Butyricicoccus* in feces (Supplementary Table 3; complete SHAP distributions for the 16S and shotgun classifiers are in Supplementary Figs. 1 and 2).

**Figure 1.**
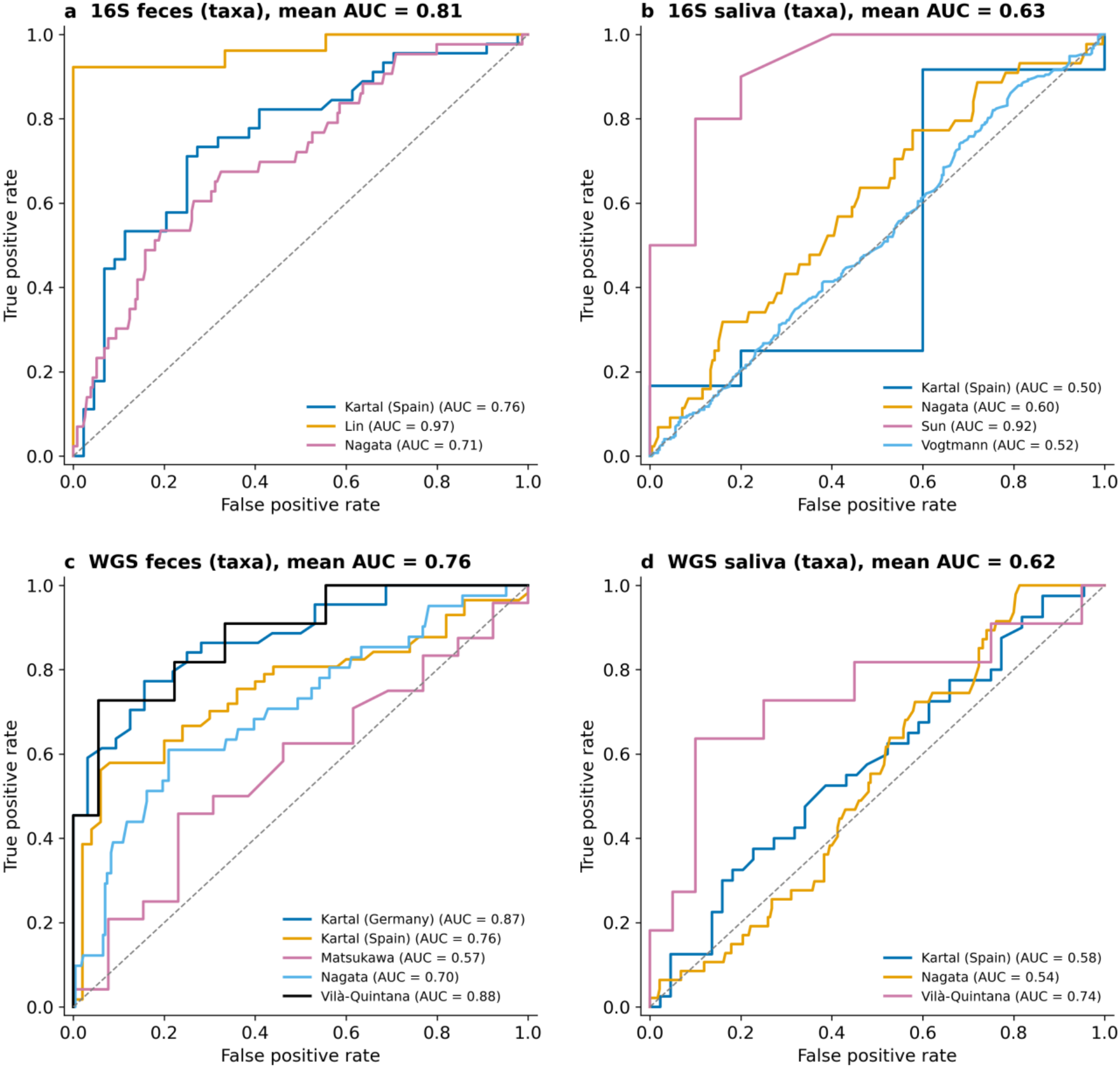
Cross-cohort classification of pancreatic cancer in all four combinations of sequencing technology and body site. Receiver operating characteristic (ROC) curves from leave-one-project-out (LOPO) Random Forest classification on the taxa feature block (genus- or family-level relative abundances after centered-log-ratio transformation): (a) 16S feces; (b) 16S saliva; (c) shotgun metagenomic (WGS) feces; (d) WGS saliva. Each curve is one held-out cohort (key), scored by a model trained on the remaining cohorts of that panel; its area under the curve (ROC-AUC) is given in the key, each panel title gives the mean ROC-AUC across that panel’s folds, and the dashed diagonal marks chance performance (ROC-AUC = 0.5). The panels rest on different cohorts and different numbers of folds, so they are not matched fold for fold. The Kartal 16S datasets come from the Spanish arm of that study and are labelled accordingly; its 16S and WGS salivary datasets are disjoint patient batches of that cohort (Methods).

**Figure 2.**
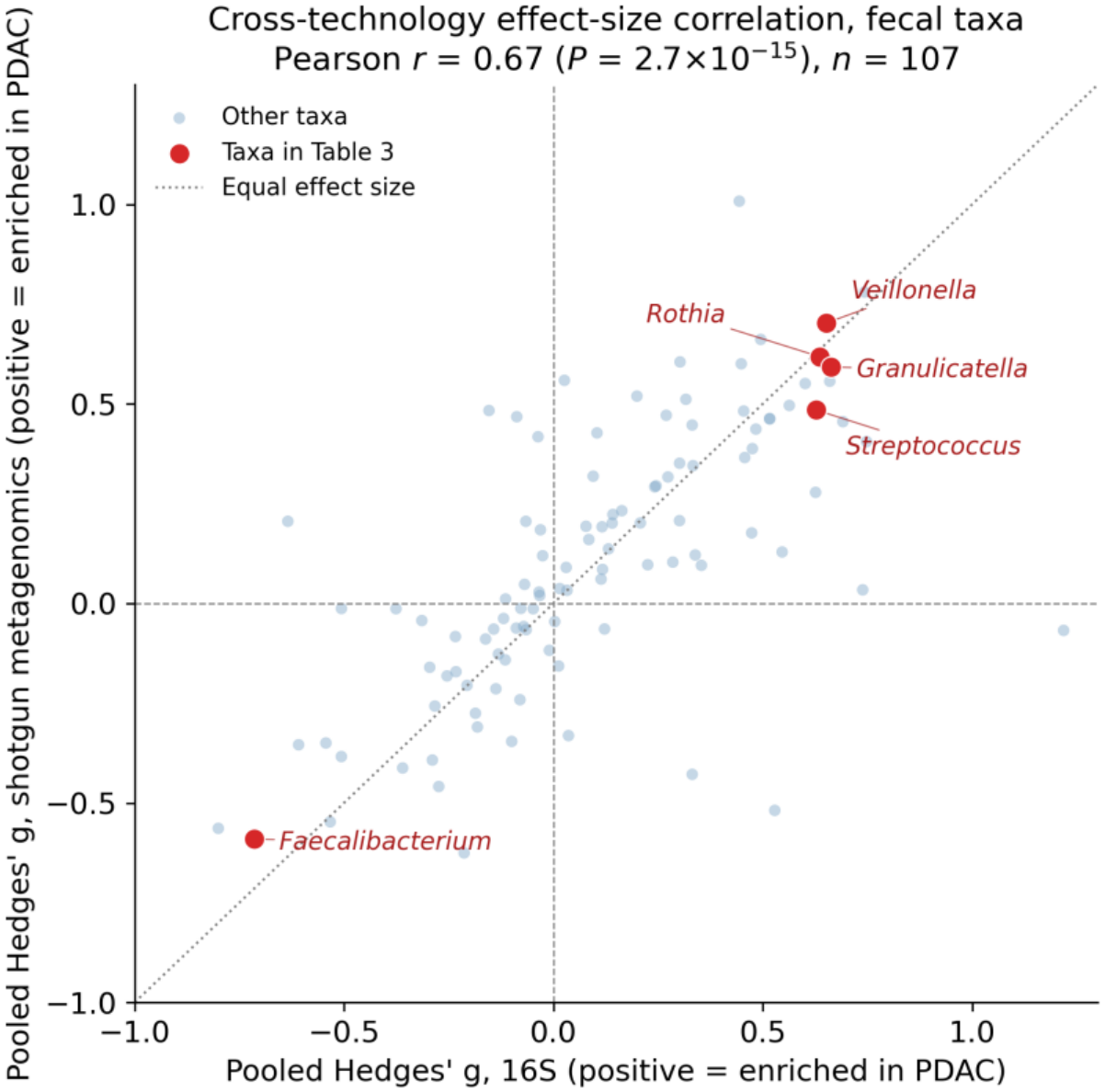
Cross-technology agreement of effect sizes for fecal taxa. Each point is one genus- or family-level taxon testable in both the 16S and the shotgun (WGS) fecal datasets (n = 107). The x axis gives its pooled effect size (Hedges’ g, combined by DerSimonian-Laird random-effects meta-analysis) in the 16S datasets and the y axis the same quantity in the WGS datasets; positive values indicate enrichment in PDAC. Larger points are the taxa listed in Table 3 (key); the dotted diagonal marks equal effect size in both technologies and the dashed lines mark zero. Pearson r = 0.67 (P = 2.7×10⁻¹⁵). The corresponding pathway and salivary analyses are in Supplementary Fig. 3.

Two candidate cohorts were excluded after processing, as described in Methods: a saliva cohort whose case/control label rested on an undocumented sample-alias convention whose decoded counts could not be reconciled with its source publication’s reported sample sizes, and a fecal cohort whose case/control status was completely confounded with sequencing run. Neither was excluded because of any effect on downstream results, and both were nonetheless carried through the full pipeline to quantify what that effect would have been (Supplementary Table 4). Including the label-unverifiable cohort degraded cross-cohort performance in saliva but not in feces, and it also moved the PDAC-only transportability result. Including the batch-confounded cohort left Random Forest performance essentially unchanged and raised L1-logistic performance in every block, and when held out it was itself classified at ROC-AUC 0.71 to 0.75 by models trained only on the other fecal cohorts. Because those models never saw its flowcells they cannot have learned its particular batch artifact, so this is more consistent with the dataset carrying a genuine signal than with a purely technical separation; the confounded design is what makes that untestable. A feature corresponding to reads unclassified at every taxonomic rank, which had previously ranked third by SHAP importance in saliva, was also excluded from all final taxa-block analyses reported in this manuscript.

### Within-cohort performance benchmark

Repeated stratified k-fold cross-validation within a single saliva cohort, requiring no cross-study transfer, showed within-cohort separability substantially higher than the cross-cohort result (mean ROC-AUC 0.79–0.86 across both cohorts and all three feature blocks; Supplementary Table 5). This is consistent with each cohort containing a detectable signal, whether biological, technical, or some combination, and with the cross-cohort deficit reflecting a failure of that signal to transfer across studies rather than an inability to detect any signal at all; within-cohort separability alone cannot distinguish biological signal from cohort-specific collection or processing confounding.

### Transportability assessment on PDAC-only cohorts

Case-control-trained classifiers were applied to PDAC-only cohorts held out of training, and the result depended strongly on the feature block (Supplementary Table 6). In the combined block, the large majority of 16S saliva PDAC-only samples scored above the corresponding LOPO decision threshold (94% to 100%), whereas the two fecal PDAC-only cohorts did so in a minority of samples (25% and 38%). In the taxa and pathways blocks no 16S saliva PDAC-only sample did (0%) while 28% to 72% of the fecal samples did, reversing the contrast, and the WGS salivary cohort showed the opposite block dependence. The decision threshold itself differs several-fold between blocks (for 16S saliva, 0.33 for the combined block against 0.74 to 0.75 for taxa and pathways). The two fecal cohorts also differ from each other: Sawada et al. scored 25% to 29% above threshold in every block, whereas Zhao et al. ranged from 35% to 72%. We therefore do not read this assessment as evidence for or against a body-site difference; it is a block- and threshold-dependent observation that also varies between cohorts of the same body site, and it remains unresolved.

### Cross-cohort classification of shotgun metagenomes

The same LOPO design was applied to five WGS fecal cohorts (n = 519) and three WGS salivary cohorts with both classes (n = 397; the fourth salivary WGS cohort, Matsukawa, was PDAC-only and scored as a transportability-assessment cohort). WGS fecal classification generalized somewhat less well than 16S at the taxon level (species ROC-AUC 0.76 versus 16S genus-level 0.81) but outperformed 16S at the pathway level (0.75 versus 0.66), consistent with HUMAnN pathway abundance being measured directly rather than imputed from 16S phylogenetic placement. WGS saliva classification was again substantially weaker than WGS feces in every feature block (Table 2), reproducing the saliva-feces gap already observed in 16S data in an independent sequencing technology and processing pipeline. Per-fold taxa-block ROC-AUC ranged from 0.57 to 0.88 across the five held-out WGS fecal cohorts and from 0.54 to 0.74 across the three held-out WGS salivary cohorts, again too few folds per body site to support a formal significance test of the body-site difference (Figure 1).

**Table 2.**
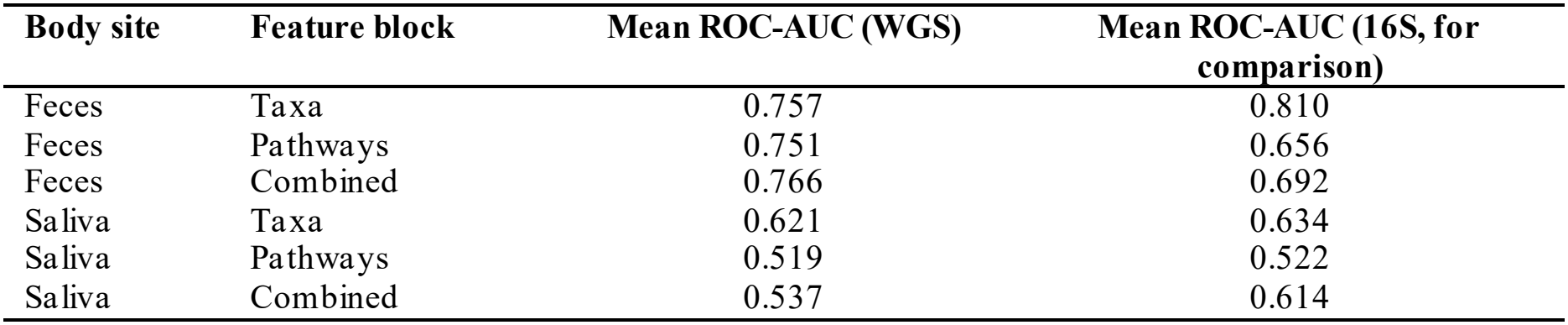
Mean LOPO ROC-AUC (Random Forest) by body site and feature block, WGS feces (5 cohorts) and saliva (3 case-control cohorts), against the corresponding 16S result (feces 3 cohorts, saliva 4 cohorts; PR-AUC, the area under the precision-recall curve, and L1-logistic results in Supplementary Table 1).

| **Body site** | **Feature block** | **Mean ROC-AUC (WGS)** | **Mean ROC-AUC (16S, for comparison)** |
|---|---|---|---|
| Feces | Taxa | 0.757 | 0.810 |
| Feces | Pathways | 0.751 | 0.656 |
| Feces | Combined | 0.766 | 0.692 |
| Saliva | Taxa | 0.621 | 0.634 |
| Saliva | Pathways | 0.519 | 0.522 |
| Saliva | Combined | 0.537 | 0.614 |

### Cross-technology replication of individual taxa and pathways

Direction-of-association agreement between 16S and WGS was assessed for genus- and family-level taxa and for MetaCyc pathways testable in both modalities. For feces, agreement was 82.2% for 107 taxa and 67.7% for 362 pathways; for saliva it was lower, at 55.2% for 67 taxa and 49.8% for 283 pathways. Effect-size magnitude (pooled Hedges’ g) correlated significantly between modalities at both body sites, more strongly for feces (taxa r = 0.671; pathways r = 0.552) than saliva (taxa r = 0.483; pathways r = 0.322; all P ≤ 2.9×10⁻⁸) (Figure 2; the fecal pathway and salivary equivalents are in Supplementary Fig. 3).

*Faecalibacterium* depletion was the most broadly replicated fecal finding and *Streptococcus*, *Veillonella*, *Granulicatella* and *Rothia* enrichment the next; the per-feature counts are in Table 3, and the one directional exception is the shallowly sequenced Matsukawa shotgun cohort. *Escherichia* enrichment became testable across technologies only after the 16S label Escherichia_Shigella was merged with its shotgun equivalent, a comparison the two vocabularies had previously prevented; it agreed in direction but was individually significant in one dataset only, so its support is pooled rather than per-dataset. At the pathway level, cobalamin (vitamin B12) biosynthesis (COBALSYN-PWY) was depleted in PDAC. No salivary taxon met the reproducibility criterion: the three with the smallest pooled P values, *Neisseria*, *Haemophilus* and *Lachnoanaerobaculum*, were each depleted in all seven salivary datasets but individually significant in one, and each also ranked among saliva’s top classifier-derived taxa (Supplementary Table 3). Because they were selected by pooled P value we treat them as exploratory, and no salivary pathway reached the consistency of the fecal cobalamin finding.

**Table 3.** Selected cross-modality candidate taxa and pathways, feces and saliva. Reproducibility score is the proportion of tested cohort-technology datasets both individually significant and consistent with the cross-study majority direction; two fecal cohorts and one salivary cohort each contribute both a 16S and a WGS dataset to this count (Methods), so it is a descriptive count, not independent inferential evidence. The principal pooled-significance evidence for each feature is the six-estimate cohort-level analysis reported in Results, which addresses cohort-level pseudo-replication. Taxa tested in fewer than eight fecal datasets (Granulicatella, Rothia) fell below the 10% prevalence filter (see Methods) in the remaining datasets. Fecal features are those tested in at least six datasets with a reproducibility score of at least 0.6. ^a)^ No salivary taxon met this criterion; the three salivary taxa shown have the smallest pooled P values among taxa tested in at least six datasets, were selected by that P value, and are exploratory.

| **Feature** | **Body site** | **Type** | **Datasets tested** | **Datasets significant** | **Direction** | **Reproducibility score** | **Cohort-level pooled P** |
|---|---|---|---|---|---|---|---|
| *Faecalibacterium* | Feces | genus | 8 | 6 | depleted | 0.750 | 9.4×10<sup>−5</sup> |
| *Streptococcus* | Feces | genus | 8 | 5 | enriched | 0.625 | 0.0040 |
| *Veillonella* | Feces | genus | 8 | 5 | enriched | 0.625 | 0.0070 |
| *Granulicatella* | Feces | genus | 6 | 4 | enriched | 0.667 | 0.00024 |
| *Rothia* | Feces | genus | 6 | 5 | enriched | 0.833 | 0.00037 |
| COBALSYN-PWY | Feces | pathway | 8 | 5 | depleted | 0.625 | 0.0062 |
| PWY-5505 | Feces | pathway | 8 | 5 | depleted | 0.625 | 0.047 |
| PWY-5837 | Feces | pathway | 8 | 5 | enriched | 0.625 | 0.0070 |
| PWY-7456 | Feces | pathway | 8 | 5 | depleted | 0.625 | 0.0086 |
| *Neisseria*<sup>a</sup> | Saliva | genus | 7 | 1 | depleted | 0.143 | 0.0059 |
| *Haemophilus*<sup>a</sup> | Saliva | genus | 7 | 1 | depleted | 0.143 | 0.0068 |
| *Lachnoanaerobaculum*<sup>a</sup> | Saliva | genus | 7 | 1 | depleted | 0.143 | 0.0024 |

Inverse-variance-weighted pooling recovered signal that unweighted vote-counting understated: several taxa with a low reproducibility score by vote count (*Fusicatenibacter*, *Gemella*, *Hungatella*, *Ruminococcus*) had strongly significant pooled effects (P < 2×10⁻⁸). A repeated-downsampling analysis showed that several fecal findings, and most salivary findings, were considerably less robust at reduced, single-cohort sample sizes than full-cohort q values alone suggested, particularly where the case:control ratio was unbalanced. How the 13 twice-sequenced Kartal Spain patients were resolved did not change the direction of any fecal Table 3 feature.

Because two fecal cohorts (Kartal Spain, Nagata) and one salivary cohort (Nagata) each contributed a 16S and a shotgun dataset from the same recruited patients (Methods), the eight fecal and seven salivary cohort-technology datasets above are not independent observations at the cohort level, and their vote-counting and pooled-effect-size numbers should not be read as inferential evidence on their own. The principal pooled-significance evidence is instead six cohort-level estimates per body site (six independently recruited cohorts for feces, five independent studies for saliva; Methods), obtained by collapsing each paired cohort’s two estimates into one before pooling with restricted-maximum-likelihood tau² estimation and a Knapp-Hartung small-sample correction^33,34^. Every Table 3 feature remained nominally significant under this analysis (Table 3, last column), as did *Escherichia* as a separately examined nomenclature-harmonization candidate (P = 0.033); PWY-5505 was only marginally so (P = 0.047) and is this analysis’s most heterogeneous feature. Repeating the cohort-level pooling for every feature testable in at least six datasets, the threshold the selection rule itself used, gives 740 features across the four screens. A Benjamini-Hochberg correction within each screen leaves 12 of the 13 selected features (the 12 in Table 3 and *Escherichia*) at q < 0.10, and 11 of 13 when it is applied across all 740 together; the exceptions are PWY-5505 and, across screens only, *Escherichia* (Supplementary Table 7), the two features identified above as the weakest. The pooled P values of the rest are therefore not merely descriptive, although all were chosen after the per-study results had been seen.

Three further checks agreed (Supplementary Table 7). Repeating the six-estimate pooling with only the 16S, or only the shotgun, estimate for each paired cohort, independence-preserving specifications that avoid the fixed-effect combination above, which treats a cohort’s two technologies as independent and so understates the combined estimate’s variance, left every feature significant except PWY-5505, which was significant on the paired cohorts’ shotgun estimates and marginal on their 16S estimates. Pooling the original, pseudo-replicated eight or seven datasets without correcting for cohort-level clustering, the convention used in prior cross-cohort microbiome literature, gave the same qualitative conclusion for every feature; that pseudo-replicated count, not the cohort-level analysis, is what Table 3’s reproducibility score and dataset columns describe. Dropping each independent cohort in turn left *Faecalibacterium*, *Veillonella*, three of the four pathways and all three salivary candidates significant whichever cohort was removed, whereas *Streptococcus* (four of six), *Escherichia* (three of six) and PWY-5505 (one of six) did not. These are the three least robust features under cohort omission, and the same three the other analyses single out; none rests on one cohort alone, but each is sensitive to which cohorts are included.

### Same-patient concordance between 16S and WGS

Sequencing runs for Nagata et al. (feces and saliva) and Kartal et al. (feces) were deposited under the same BioProject accession for both technologies and shared the identical sample accession (see Methods). This yielded 272, 269, and 89 genuinely paired same-specimen samples, respectively; Kartal saliva yielded no pairs, since its 16S and WGS arms were confirmed to be disjoint patient batches. The Nagata feces N differs from Table 1’s 270 because this concordance analysis requires only taxonomic, not pathway, data, and is further restricted to patients with a matched 16S run (see Methods). Per-taxon and per-patient median Spearman rho each average over only one of the two non-independence axes in this patient-by-taxon data (across patients for one taxon, or across taxa for one patient). Both were consistently strong across all three combinations (median rho 0.77– 0.85; Table 4, Figure 3; Kartal Spain feces and Nagata saliva shown in full in Supplementary Fig. 4) and are the more defensible summary of concordance. The pooled rho across all patient-by-taxon pairs together (0.76–0.85) is reported for completeness, but it treats thousands of non-independent observations as independent, so its nominally tiny *P* value is not a meaningful measure of confidence and is not emphasized further here. Two genera, *Eubacterium* and *Oscillibacter*, showed weak or negative concordance in both fecal cohorts, and *Clostridium*, one of the six genus-synonym mappings applied in the cross-technology replication test (Methods), likewise showed weak concordance in both, a limitation specific to that mapping rather than to the concordance analysis generally.

**Table 4.** Same-patient, same-sample cross-modality concordance. Per-taxon and per-patient median rho, with bracketed 95% bootstrap confidence intervals (5000 resamples of taxa or patients respectively), are the primary evidence (above); pooled rho and its P value are reported for completeness but, computed across thousands of non-independent patient-by-taxon pairs, the P value’s nominal magnitude (every pooled P value was below 1×10⁻³⁰⁰) should not be read as a meaningful confidence measure.

| **Cohort/site** | **N patients** | **Shared taxa** | **Pooled rho** | **Per-taxon median rho** | **Per-patient median rho** |
|---|---|---|---|---|---|
| Nagata, feces | 272 | 78 | 0.769 | 0.819 [0.757, 0.865] | 0.777 [0.770, 0.783] |
| Nagata, saliva | 269 | 49 | 0.847 | 0.782 [0.753, 0.844] | 0.854 [0.845, 0.862] |
| Kartal Spain, feces | 89 | 91 | 0.756 | 0.781 [0.757, 0.813] | 0.769 [0.758, 0.777] |

**Figure 3.**
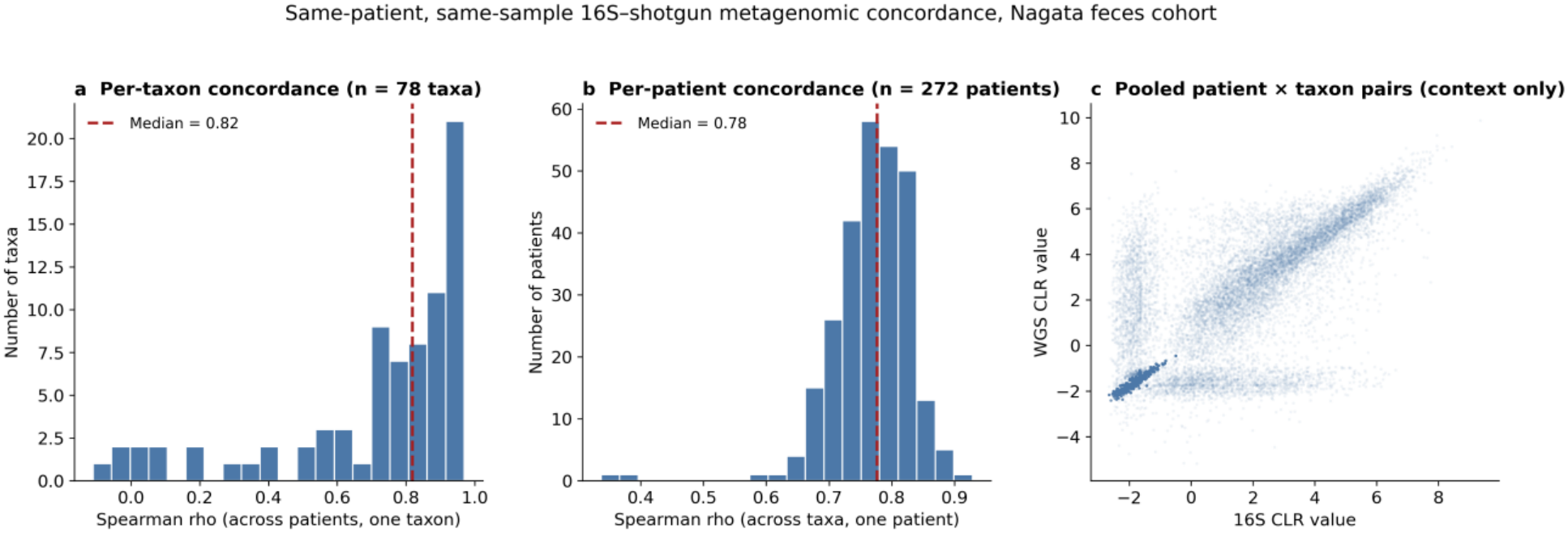
Same-specimen agreement between 16S and shotgun profiles in the Nagata fecal cohort. For each patient, the 16S and WGS profiles were prevalence-filtered and centered-log-ratio (CLR) transformed separately and compared on the genus- and family-level taxa retained in both. (a) Spearman correlation between the two technologies across patients, one value per taxon (n = 78 taxa); the dashed line marks the median (ρ = 0.82). (b) Spearman correlation across taxa, one value per patient (n = 272 patients); the dashed line marks the median (ρ = 0.78). (c) All patient-by-taxon pairs pooled, for context only: points are semi-transparent, so overlapping points appear darker, and the pairs are not independent. Bootstrap 95% confidence intervals of the medians are given in Table 4.

### Cohort and technology barriers on a common scale

The two comparisons above measure different things: same-specimen concordance is an agreement between abundance profiles, whereas cross-cohort classification is the transfer of a disease model between populations. To place both on one scale we used the cohorts profiled with both technologies, split their patients into disjoint halves and evaluated each training set four ways: on the held-out half of the same cohort in the same technology, on those same held-out patients’ profiles from the other technology, on a different cohort in the same technology, and on a different cohort in the other technology (Methods). Crossing a technology cost about 0.03 ROC-AUC (0.708 to 0.677 pooled; 0.024 to 0.044 across the three source cohorts), crossing a cohort about 0.10 (0.708 to 0.608), and crossing both cost no more than crossing a cohort alone (0.621; Figure 4). These are averages over three source cohorts from two research groups, and the two costs are not equally well determined. The technology cost is a paired contrast, same training set, same test cohort, only the technology of the test profiles differs, and is consistent across the eight such comparisons (median 0.031, range -0.024 to 0.048). The cohort cost compares different groups of people and varies far more across the 17 comparisons available (median 0.119, range -0.184 to 0.284), and in Nagata feces, which transfers unusually well to the other fecal cohorts, its median (0.012) is no larger than the technology cost (Supplementary Table 8). The roughly threefold ratio is therefore a central tendency across these cohorts, not a general property of the two technologies.

**Figure 4.**
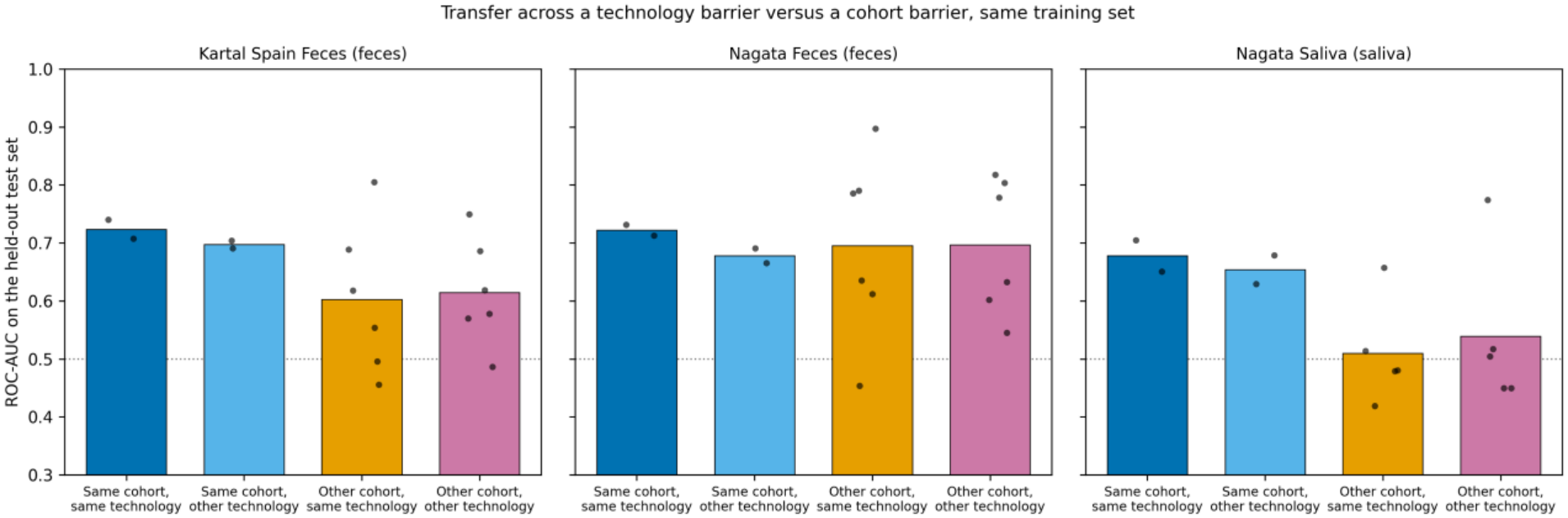
Transfer across a technology barrier compared with transfer across a cohort barrier, from the same training set. Each panel is one cohort whose patients were profiled with both technologies. Patients were split into disjoint halves 20 times and, for each split, a Random Forest trained on one half was evaluated on the held-out half of the same cohort in the same technology, on those same held-out patients’ profiles from the other technology, on a different cohort in the same technology, and on a different cohort in the other technology. Because every arm shares one training set, training size and class balance are identical across arms and only the barrier crossed differs. Bars are the mean ROC-AUC, averaged within test cohort before averaging across test cohorts; points are the individual test-set means, so a bar resting on few test sets is visible as such. Features are genus- and family-level taxa matched by name across the two technologies; the dotted line marks chance performance (ROC-AUC = 0.5).

The same paired design tests the fecal-versus-salivary difference within patients rather than between groups of studies, so that differences between the evaluated populations cannot contribute to it; the two classifiers are still trained on different sets of cohorts, which this design does not control. In the three cohorts that sampled both body sites from the same people, a classifier trained on other cohorts’ feces outperformed one trained on other cohorts’ saliva in every comparison: ROC-AUC 0.703 against 0.576 in Nagata 16S (n = 264, DeLong paired P = 0.058), 0.694 against 0.551 in Nagata WGS (n = 273, P = 0.023) and 0.766 against 0.595 in Kartal Spain WGS (n = 77, P = 0.026). Patients are matched across body sites directly from the deposited identifiers for Kartal Spain. For Nagata the identifier embeds the body site, so the match is made on its numbering; all 278 pairs formed this way agree on host sex, host age band and disease status in the deposited BioSample records, where independent numbering would be expected to agree on sex in about half of them (Methods).

### Candidate explanations for incomplete cross-cohort transfer

Amplicon variable region did not account for the incomplete transfer between cohorts: classifying the saliva cohorts separately by region gave a mean ROC-AUC of 0.53 to 0.59 for the two V3-V4 cohorts and 0.38 to 0.48 for the two V4 cohorts, against 0.52 to 0.63 in the pooled analysis. Richness correlated strongly with read depth across all 535 fecal WGS samples (Spearman ρ = 0.57, P = 2.6×10⁻⁴⁷) and remained associated with it when cohort was added to the model, and the weakest fecal WGS fold, Matsukawa (ROC-AUC 0.57), was also the shallowest cohort (median 0.99 million reads, against 4.3 million in the next shallowest). Depth did not by itself explain that fold, however: rarefying the deepest cohort to Matsukawa’s depth distribution left its median richness essentially unchanged (212, against 53 in Matsukawa), and within the Matsukawa fold read depth did not predict misclassification (ρ = 0.28, P = 0.10, n = 37; Supplementary Fig. 5).

Disease stage, testable only in Kartal Spain, likewise gave no evidence of accounting for the incomplete transfer: among the 57 staged PDAC cases none of the nine fecal Table 3 features correlated with stage (all P > 0.18), and the associations across the full control-to-stage gradient reflect the control-versus-any-PDAC step rather than a graded effect (Supplementary Fig. 6). In the same cohort, adjustment for age, sex, smoking, diabetes and obesity left all nine features nominally significant with unchanged direction, and further adjustment for self-reported antibiotic and probiotic use, heartburn medication and metformin changed the direction of none of ten features (the nine plus *Escherichia*) and reduced most estimated effects modestly, with four remaining nominally significant and five falling narrowly above 0.05 as the intervals widened with fewer complete cases and more parameters (Figure 5, Supplementary Table 9). *Escherichia* was the exception, its estimated effect falling by 43%, with metformin use both more frequent in PDAC and associated with its abundance. No medication variable was associated with the four enriched genera, and in the medication-free subsets *Veillonella* remained significant while *Streptococcus* was inconclusive. In Kartal Spain saliva, *Haemophilus*, the only selected salivary candidate significant before adjustment, remained so.

**Figure 5.**
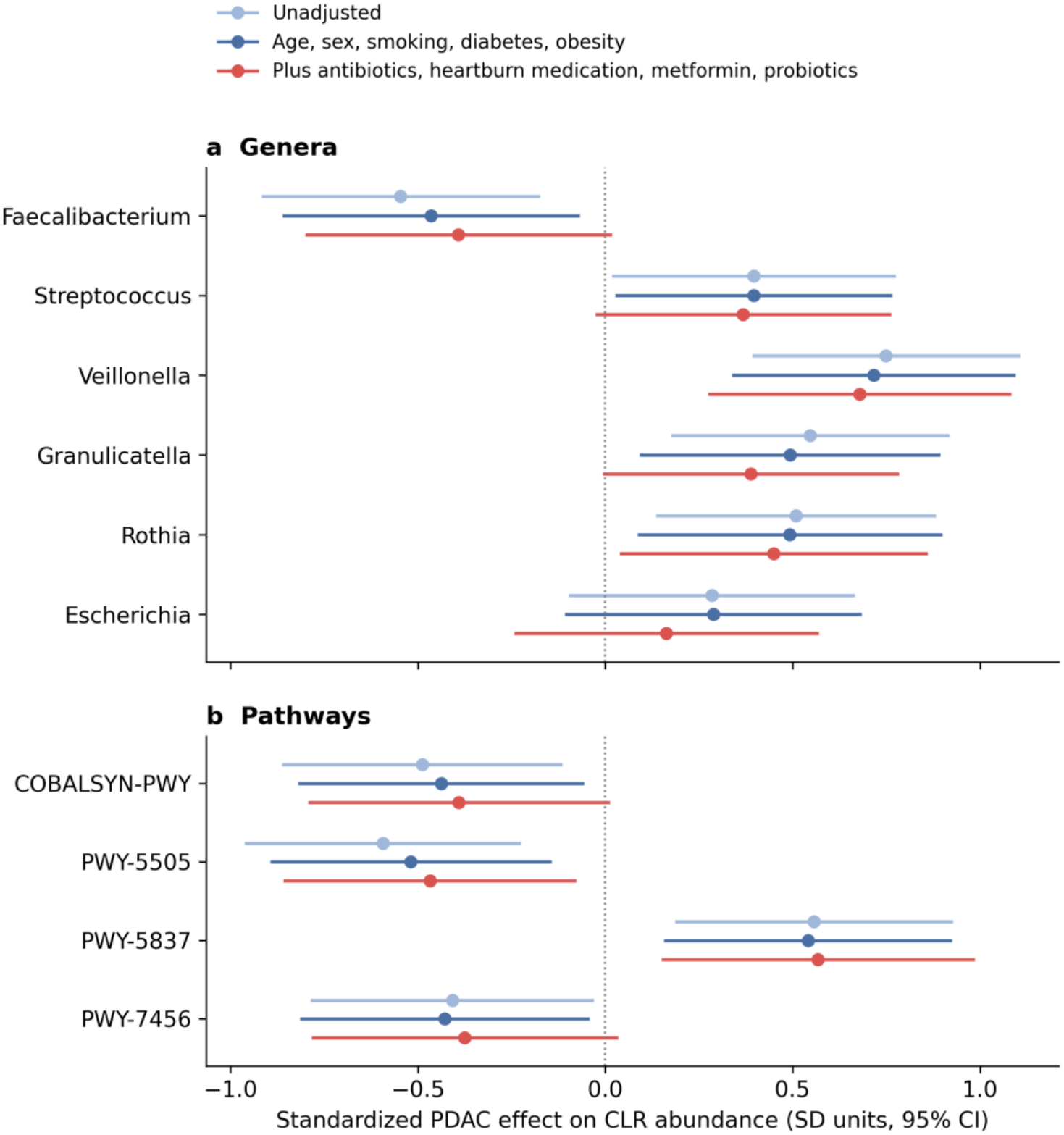
PDAC-versus-control effect on the replicated genera (a) and pathways (b) in Kartal Spain feces, before and after adjustment. Points are standardized coefficients (CLR abundance divided by its standard deviation) with 95% confidence intervals from ordinary least-squares models: unadjusted (n = 107), adjusted for age, sex, smoking, diabetes and obesity (n = 102), and additionally for self-reported antibiotic use and probiotic use (each ever in the past five years), heartburn medication and metformin (n = 97). Escherichia is shown in addition to the five replicated genera. COBALSYN-PWY, cobalamin biosynthesis; PWY-5837, menaquinone precursor biosynthesis; PWY-7456, mannan degradation.

As an exploratory test of study-specific processing bias, we applied DEBIAS-M^35^ to the leave-one-project-out classifiers, supplying the held-out cohort’s unlabeled features at fit time (ten seeded repeats per fold). The correction raised the mean ROC-AUC where the uncorrected gap was largest (16S fecal pathways 0.656 to 0.775; WGS saliva pathways 0.519 to 0.568) and left taxa performance essentially unchanged where transfer was already good, but the fecal pathway gain is carried by a single held-out cohort and one small fold fell substantially, so it is reported as a sensitivity analysis only (Supplementary Fig. 7, Supplementary Table 10, Supplementary Methods).

The eleven source studies document at least ten different DNA extraction approaches, and primer-pair groups also differ, with V3-V4 amplified in eight 16S datasets and V4 in three (Supplementary Tables 11 and 12). Because batch information is not available for these public data, extraction and primer choice could not be tested directly. Together, none of the factors we could test provided evidence that it alone accounted for the incomplete transfer.

## Discussion

This analysis was designed to test reproducibility, not to discover biomarkers. Cross-cohort classification, per-taxon replication and effect-size correlation agree that fecal signal transfers between cohorts better than salivary signal in both technologies, and 16S and shotgun profiles of the same specimen agree strongly. Together they place most of the reproducibility problem in heterogeneity between cohorts, not in the choice of sequencing technology. Placing both barriers on one scale, in the cohorts profiled with both technologies and from an identical training set, gives the same answer directly: crossing a technology cost about 0.03 ROC-AUC and crossing a cohort about 0.10, and the fecal advantage held within patients as well as between studies. The technology cost was consistent across those comparisons, but the cohort cost varied widely and was no larger than the technology cost in one of the three source cohorts, so the ratio describes these cohorts rather than the two technologies in general. Each line of evidence rests on few independent cohorts (three to five folds per body site), so the estimates are indicative, not precise.

The transfer failure, particularly for saliva, contrasts with colorectal cancer, where cross-cohort metagenomic analyses reported accurate transfer between studies: single-study signatures generally kept their accuracy in other studies (ROC-AUC lower by 0.07 on average)^36^, and leave-one-dataset-out ROC-AUC averaged 0.84 across six deeply sequenced cohorts^37^. Both used fecal shotgun data only, so our results may reflect body site and the maturity of collection and processing practice as much as PDAC biology. Kartal et al.^11^ and Nagata et al.^10^ established the Spanish, German and Japanese cohorts reanalyzed here and cross-cohort classification for this disease; the contribution of this study is harmonized reprocessing across technologies and body sites and the same-specimen comparison, not a new case-control association.

To our knowledge, neither Kartal et al. nor Nagata et al. quantified the agreement between 16S and shotgun profiles of the same specimens: Nagata et al.^10^ also sequenced 16S rRNA genes from the same fecal and salivary samples as supporting validation, reporting that OTU-level classifiers performed similarly to the shotgun models but no taxon- or sample-level comparison, and Kartal et al.^11^ used 16S for cross-body-site strain tracing and tissue validation. Comparable comparisons in other settings are broadly consistent with the agreement we found: ordination axes correlated closely in ulcerative colitis, with similar classification accuracy from either technology^38^; 16S recovered only part of the community shotgun sequencing reveals, with positively correlated shared-taxon abundances^39^; and genus-level correlations were high in a large cohort^40^. Interlaboratory comparisons of mock communities and homogenized fecal samples^22^ measure a different quantity. In colorectal cancer, a harmonized meta-analysis of 27 studies found genus-level effect sizes agreeing between 16S and shotgun datasets and classifiers transferring between technologies^21^; our fecal correlation is weaker, rests on far fewer cohorts, and only a same-specimen design tests agreement directly. The agreement argues that disagreement between technologies is not what limits transfer here, although it rests on two research groups and does not extend to the unpaired cohorts’ extraction protocols and sequencing centers.

*Faecalibacterium* depletion, *Streptococcus* and *Veillonella* enrichment and cobalamin-pathway depletion were the most consistently replicated fecal features. The source studies had reported the first three (*Faecalibacterium* and *Veillonella* by Kartal et al.^11^, Nagata et al.^10^ and Lin et al.^29^; *Streptococcus* by Nagata et al.^10^ and Vilà-Quintana et al.^32^, with only *Streptococcus mutans* enriched in Matsukawa et al.^31^); cobalamin-pathway depletion has no precedent among them. Functional replication is weaker evidence than taxonomic replication: the 16S pathway estimates are PICRUSt2 predictions from the same 16S taxonomy, not measured gene content, so the two technologies are not fully independent there and neither measures metabolic activity. That cross-modality direction agreement was nonetheless lower for pathways than for taxa indicates the predictions are not simply restating the taxonomic result. *Escherichia* enrichment extends a 16S finding of Lin et al.^29^ to shotgun data under the harmonized label and fits the colorectal cancer literature on colibactin-producing *E. coli*, but it was the least robust of the replicated features, so it warrants targeted study rather than a claim. Biological support exists but is not PDAC-specific: *Faecalibacterium* is an anti-inflammatory commensal depleted in Crohn’s disease^41^, and the parallel depletion of a mannan-degradation pathway reflects loss of fermentative capacity, not independent evidence. About half of the genera associated with individual case-control studies respond to more than one disease^42^, and Kartal et al.^11^ reported that their unconstrained model predicted PDAC for a sizeable minority of controls across 25 external metagenomic datasets, against far fewer for a model restricted to PDAC-enriched species. Separating a PDAC-specific signal from general dysbiosis would need a cross-disease stress test that we did not perform. A 2026 diagnostic-test-accuracy review of noninvasive microbiota classifiers for PDAC reached a compatible conclusion from a different direction, rating the certainty of the evidence very low and identifying under-representation of benign pancreatic comparators as a principal gap^43^; this study assesses the reproducibility of raw-data associations rather than diagnostic accuracy, so it does not close that gap.

*Streptococcus* and *Veillonella* are oral commensals, and their fecal enrichment is consistent with oral-to-gut translocation. Identical oral and fecal strains are common in healthy people, particularly *Streptococcus salivarius* and *S. parasanguinis*^44–46^, and Kartal et al.^11^ reported higher oral–fecal strain overlap in PDAC, including for *Veillonella* and *Streptococcus* species, although individual species were underpowered. Such translocation can induce intestinal T helper 1 cells in gnotobiotic mice and, in a genetically susceptible host, severe inflammation^47^. Medication is a competing explanation: a high prevalence of oral bacteria has been reported in fecal samples from users of proton-pump inhibitors (PPIs) and from patients with upper gastrointestinal cancers, particularly after surgery^28^. Among patients in Matsukawa et al.^31^, PPI or histamine H2-receptor blocker use was associated with higher *Streptococcus* and *Veillonella* species, and no healthy control used these drugs. In Kartal Spain, heartburn medication and antibiotic use in the past five years were not associated with these genera and adjustment left *Veillonella* unchanged, but recent exposure was not recorded and *Streptococcus* was inconclusive. The strain-overlap result is not independent support, because those cohorts are part of our analysis; paired oral and fecal samples from further cohorts, with medication recorded, would test whether the excess strain sharing reflects the disease or its treatment.

The PDAC-only transportability assessment did not support a body-site conclusion: the apparent saliva-versus-feces contrast appeared only in the combined feature block and reversed in the taxa and pathways blocks, where the decision thresholds also differed several-fold (Supplementary Table 6). The fecal PDAC-only cohort came from a pan-cancer screening program in which PDAC was one subgroup^28^, so a shared upper-gastrointestinal signature across cancer types, rather than a PDAC-specific one, could explain its consistently low fraction above threshold; its metadata do not retain the comorbidity, medication or surgical-status fields needed to test this. The second fecal PDAC-only cohort, a single-centre case series, scored higher and more variably, so the two fecal cohorts do not behave alike and cohorts of one body site can differ here as much as the body sites do.

The explanation for the incomplete transfer is narrowed, not resolved. DNA extraction is a leading candidate: extraction protocol had a larger effect than library preparation or storage among 21 protocols applied to the same fecal samples^16^. The exploratory DEBIAS-M correction^35^ is consistent with partly correctable processing bias, but it does not identify the responsible factor; testing extraction directly would need batch-level information that public data do not provide. We applied this correction only to the classifiers, which carry a model from one cohort to another and are therefore degraded by processing bias directly, whereas the per-study replication test never compares cohorts with one another; DEBIAS-M also learns its correction from the disease labels, which would make it circular to apply ahead of a differential-abundance test.

This study has several limitations. Because it reprocesses public data, host and treatment factors that shape the microbiome could not be controlled: dietary intake was unavailable for every cohort, and medication data were in the public metadata only for Kartal Spain, as self-reported use that cannot capture recent exposure, including proton-pump inhibitors. Adjustment there left the direction of all tested candidate associations unchanged and reduced most effect sizes modestly, with *Escherichia* the exception, but it is a single-cohort check with limited power. Chemotherapy, surgery and biliary stenting are further PDAC-specific exposures; treatment status at sampling ranges from treatment-naive to a cohort in which about a third of patients had received chemotherapy, and is not stated for four cohorts (Supplementary Table 12). Such cohort-level differences could produce case-control signals that do not transfer, but they cannot affect the same-patient 16S-versus-shotgun concordance, which does not use disease labels. Case definition is also not uniform: five cohorts report pancreatic cancer with no stated histological type, one is defined by ICD-10 code, and two of the 24 patients of Matsukawa et al.^31^ did not have conventional PDAC (Methods), so these cases are predominantly, but not verifiably all, PDAC. All cohorts are cross-sectional samples from patients with diagnosed disease, and control selection also differs (Supplementary Table 12): the controls of Sun et al.^25^ were much younger than the patients, and that cohort had the highest held-out ROC-AUC in every feature block. Some cohort-specific signal may therefore reflect control selection, and the results do not address pre-diagnostic or screening performance or the direction of causation.

Power and independence are also limited: there are three to five held-out cohorts per body site and technology, the two smallest 16S saliva cohorts have fewer than 25 samples, so their held-out estimates are very imprecise, and the candidate features were selected from several hundred tested, though they retain q < 0.10 under a correction across every feature screened. Datasets from the same patients (16S and shotgun from Kartal Spain and Nagata) are not independent, and the disjoint Kartal saliva 16S and shotgun arms come from the same study; extraction, primers and databases differ between cohorts; and fewer than half of the 16S genera at either body site could be matched by name to the shotgun data. Finally, the study set is not exhaustive: datasets under controlled access or embargo could not be used, and studies of oral material other than saliva, including a prospective pre-diagnostic oral-wash cohort (Supplementary Table 13), fell outside the saliva-and-feces design.

Reprocessing public 16S and shotgun data from eleven studies shows that a small set of fecal taxa and pathways (*Faecalibacterium* depletion, *Streptococcus* and *Veillonella* enrichment, cobalamin-pathway depletion) replicates across cohorts and technologies, that fecal signal transfers between cohorts better than salivary signal, and that 16S and shotgun profiles of the same specimen agree strongly. Heterogeneity between independently recruited and processed cohorts, not the sequencing technology, appears to be the more important obstacle, a distinction no single-cohort study can draw. Future studies should favor fecal sampling, which generalized better across the cohorts available here, treat single-cohort findings as provisional until validated under harmonized processing, and profile the same specimens with both technologies; a prospective, fecal-first validation of this signature with recorded medication and diet should precede any proposal for clinical screening.

## Methods

### Literature and repository search

Candidate studies were identified in two stages. The initial search was run in January and February 2026 and combined the acronym PDAC with the terms 16S and WGS in PubMed, alongside direct browsing of NCBI SRA and BioProject records for deposited datasets, and was expanded in September 2026 with the terms microbiota, gut microbiota and salivary microbiota. Sequence processing began on the datasets identified at that stage. The search was then broadened and re-run on 20 October 2026, and the counts reported here are from that final search.

The final PubMed query combined disease terms with microbiome and sequencing terms in the title and abstract fields: (“pancreatic ductal adenocarcinoma” OR PDAC OR “pancreatic cancer” OR “pancreatic carcinoma” OR “pancreatic adenocarcinoma” OR “pancreatic neoplasm*” OR “pancreatic tumor*” OR “pancreatic tumour*” OR “cancer of the pancreas”) AND (microbiome OR microbiota OR metagenom* OR 16S OR shotgun OR dysbiosis OR “gut flora” OR “oral bacteria” OR “gut bacteria”), without language restriction and for publications from 2000 onward. It returned 745 records; 364 were reviews, meta-analyses, editorials, comments or other non-primary publication types, and the remaining 381 were screened on title and abstract (a keyword pre-screen for sequencing of human fecal or salivary samples, followed by manual review). BioProject was searched with a shorter set of the same disease and microbiome terms and returned 107 projects; projects without a linked publication were assessed directly from their repository records. Exact strings, dates and record counts for every search are given in Supplementary Table 14. Together the searches returned 66 distinct candidate studies, datasets or BioProjects (Supplementary Table 13), and all eleven studies included in the analysis were returned by the final PubMed search.

### Eligibility criteria

Studies were eligible if they reported 16S rRNA gene or shotgun metagenomic sequencing of salivary or fecal samples from patients with PDAC and a comparator group (non-cancer controls, for cross-cohort classifier training, or PDAC-only case series, for transportability assessment), with sequence data and case/control metadata retrievable from a public repository.

Each source study’s own designations were followed. Case definitions (Table 1) were PDAC (Kartal et al., Nagata et al., Vilà-Quintana et al.), histologically defined adenocarcinoma (Vogtmann et al.), ICD-10 C25 codes (Chung et al.), or pancreatic cancer without a stated histological type (Lin et al., Sun et al., Tan et al., Sawada et al., Zhao et al.); 22 of the 24 patients of Matsukawa et al. had PDAC, one had an intraepithelial neoplasia and one an adenocarcinoma with an intraductal papillary mucinous neoplasm. Because PDAC accounts for more than 90% of pancreatic cancers^1^, we refer to all cases as PDAC. Specimen designations were read the same way: Tan et al. call their oral specimens saliva in the Methods and Discussion but oral wash in one Results sentence and one figure legend, and Kartal et al. call theirs saliva or salivary throughout except for a single parenthetical qualification as saliva (mouthwash); in both cases we followed the predominant designation in the source study.

A study was excluded at screening if any of the following applied. Its sequence data could not be accessed: not deposited or not shared, no accession located, no data available under the stated accession, embargoed, under controlled access, or available only on author request. Case/control status could not be verified from a documented metadata field. The deposited data contained neither a non-cancer control group nor a predominantly untreated, PDAC-labelled series usable for the transportability assessment (for example, a PDAC-only deposit whose controls were taken from another study, or comparators with other pancreatic disease only). The relevant body-site arm contained 10 or fewer samples and no larger companion arm from the same research group. The sampled material was tumor, pancreatic or bile-duct tissue, blood, or an oral specimen that the source study designated as something other than saliva (for example oral wash, rinse or swab), rather than saliva or feces. Bacterial 16S or shotgun sequencing had been replaced by fungal ITS sequencing. The record was not a primary sequencing dataset (for example, a reanalysis of already deposited data, a Mendelian randomization study, or a study using targeted qPCR instead of sequencing). Most PDAC samples were collected during or after anticancer treatment, so that the dataset does not represent untreated disease. The sequenced samples came from an animal model rather than human participants.

Sixty-six distinct candidate studies were assessed. Fifty-three were excluded at screening, before any sequence processing began. The remaining thirteen candidates entered sequence processing. Eleven met all inclusion criteria and were retained for analysis (nine with 16S data, four with WGS data; two studies contributed both). Two candidates were excluded after processing. For the first, its case/control labels rested entirely on an undocumented sample-alias convention, and its decoded case counts could not be reconciled with its source publication’s reported sample sizes even after the decoding rule was revised. For the second, case/control status proved to be completely confounded with sequencing run: all 50 control samples were sequenced on one flowcell and all 44 case samples on another, with no overlap, so no difference between the groups in that dataset can be attributed to disease rather than to batch. This was established from the Illumina run identifiers in the read headers of all 94 runs; the same check was applied to every included 16S cohort whose deposited reads retain those headers, and in each case the two groups share flowcells. In both exclusions the design or verifiability failure, not any observed effect on downstream results, is the basis for exclusion; those effects were assessed afterward, only as the sensitivity analyses reported in Results.

### 16S rRNA gene sequencing and processing

Nine 16S rRNA BioProjects (11 study-by-body-site datasets) were processed in QIIME2 (amplicon distribution 2026.1) (Table 1). Primers were removed with cutadapt (5.1) using primer sequences, error rate, and minimum overlap tuned to each study’s amplicon design (Supplementary Table 11); untrimmed reads were discarded. Reads were denoised with DADA2, with forward and reverse truncation length and maximum expected error tuned per sequencing run from quality profiles; samples were retained only if depth after denoising reached 8,500 non-chimeric reads. Taxonomy was assigned to amplicon sequence variants with a consensus BLAST classifier (q2-feature-classifier classify-consensus-blast; 97% minimum identity, 80% query coverage, minimum consensus 0.51, E-value 0.001, both strands) against SILVA 138.2, and variants classified as mitochondrial, chloroplast, or eukaryotic were removed. Genus-level taxonomic tables were produced by collapsing the filtered feature table at rank 6 (genus) of the SILVA taxonomy string; variants unresolved to genus retained their next-highest resolved rank, typically family. Predicted MetaCyc pathway abundance was generated from the same filtered table with PICRUSt2 (2.6.2).

### Shotgun metagenomic sequencing and processing

Five fecal WGS BioProjects with both PDAC and control samples were identified: Kartal et al.^11^ (Spain discovery cohort and Germany validation cohort), Matsukawa et al.^31^, Nagata et al.^10^ (the same BioProject accession as the 16S Nagata cohort, but a distinct set of sequencing runs), and Vilà-Quintana et al.^32^. Reads were quality- and host-filtered with KneadData (0.12.0), which internally invokes Trimmomatic (0.38) with quality-trimming parameters (leading/trailing quality thresholds, sliding-window threshold, minimum length, and, for one cohort, a fixed head crop) tuned per study from that study’s own FastQC output (Supplementary Table 15). Host reads were removed by alignment to the hg37dec_v0.1 human genome reference with Bowtie2 (2.5.4), discarding a read pair only when both mates align to host. Taxonomic profiling used MetaPhlAn (4.1.1) against the CHOCOPhlAn SGB database (mpa_vJun23_CHOCOPhlAnSGB_202403); functional profiling used HUMAnN (3.9) with each sample’s own MetaPhlAn profile supplied directly, searching the matched ChocoPhlAn pangenome database and UniRef90 (uniref90_201901b_full, via DIAMOND 2.1.10). The same pipeline was applied to salivary WGS data from four of these research groups (Kartal Spain, Matsukawa, Nagata, Vilà-Quintana).

### Feature tables and dataset assembly

For 16S data, genus-level taxonomic abundance and PICRUSt2 pathway abundance tables were exported per study-by-body-site combination. Reads were obtained from ENA except for Tan et al., whose ENA-hosted FASTQ files carry a single base-quality value for every position, so that DADA2’s quality-dependent error model would have had no information to fit; those reads were taken instead from the corresponding SRA Normalized objects, which retain the submitted per-base qualities. Processing the two versions gave genus-level profiles correlated at Pearson r = 0.99999, so this affects provenance rather than results. For WGS data, species-level tables were derived directly from MetaPhlAn’s hierarchical output, and genus- and family-level tables were produced by summing species sharing the same lineage tag, to allow comparison against 16S data, which resolves at mixed taxonomic ranks (approximately 90% genus, 7% family, the remainder coarser). HUMAnN pathway tables were filtered to unstratified rows, excluding the UNMAPPED and UNINTEGRATED bookkeeping categories, and pathway identifiers were normalized to match PICRUSt2’s convention. Twenty study-by-body-site datasets passed all processing steps and were retained for analysis, ranging from 15 to 558 samples per dataset: eleven with 16S data and nine with WGS data (five feces, four saliva), all listed in Table 1, of which four 16S datasets and one WGS dataset are PDAC-only cohorts used only for transportability assessment (below), not classifier training. Two WGS BioProjects with no usable disease-status field in standard metadata (Matsukawa, Vilà-Quintana) were decoded from sample library-name conventions, and decoded case/control counts were compared with each study’s published sample sizes. For Matsukawa feces the deposit holds 24 patient and 18 control runs; the 18 controls include five single-end runs (SRR12730841, SRR12730885, SRR12730888, SRR12730893, SRR12730894), which were not processed so that all processed runs share the paired-end layout of the 24 patient runs, leaving 13 controls. With these five runs accounted for, the decoded counts agree with the published sizes. This comparison is the operative distinction from the one cohort excluded after processing (above) for an unverifiable label: that cohort’s decoded counts could not be reconciled with its source publication’s reported totals, even after the decoding rule was revised. Thirteen patients in the Kartal Spain fecal cohort, and three in its saliva arm, had been sequenced twice; the lower-read-depth run was retained per patient, a choice subsequently shown not to materially affect downstream results (reported in Results).

### Compositional data preprocessing

Preprocessing was applied identically to 16S and WGS data. Within each cross-validation training partition (or, for the per-study replication test, within each study), features were filtered by prevalence, retaining taxa or pathways present in at least 10% of samples. Relative abundances were closed by total-sum scaling, zero values were replaced using multiplicative replacement, and the closed composition was centered-log-ratio (CLR) transformed. For cross-validation, the prevalence mask was fit on the training partition only.

### Predictive models and cross-validation designs

For 16S data, L1-penalized (LASSO) logistic regression and Random Forest classifiers were trained on three feature blocks (taxa, pathways, and their combination); for WGS data, Random Forest only. Random Forest used 800 trees for cross-cohort analyses (600 for within-cohort analyses), the square-root max-features rule, minimum leaf size of 1, balanced class weights, and a fixed random seed (123) for every reported run; L1-logistic regression used the saga solver (fixed random seed 123) with a fixed regularization strength (C=1.0, not cross-validated) and balanced class weights on standardized CLR features, with the scaler and compositional preprocessing fit on the training partition only within each fold. Cross-cohort generalization was assessed by leave-one-project-out (LOPO) cross-validation, in which each case-control study was held out in turn while the model trained on all remaining case-control studies of the same body site and sequencing modality, run separately for 16S saliva, 16S feces, WGS feces, and WGS saliva. A 16S saliva analysis stratified additionally by amplicon variable region (V3-V4 versus V4) tested whether region alone accounted for weak saliva generalization. Within-cohort performance, a benchmark for achievable classification in the absence of any cross-study batch effect, was estimated by repeated stratified 5-fold cross-validation (the same fixed seed, 123; 3 repeats for Kartal, 2 repeats for Sun) inside the two smallest 16S saliva cohorts.

### Sensitivity analyses for cross-cohort non-transfer

Three further analyses tested candidate explanations for incomplete cross-cohort generalization, in addition to the amplicon-region stratification described above. Sequencing depth was assessed across all WGS fecal samples by Spearman correlation between read depth and observed taxonomic richness (and, with cohort as a covariate, by linear regression of richness on log10 read depth), and, as a direct test of whether reduced sequencing depth alone could reproduce the observed richness deficit, by multinomially rarefying a deeply sequenced cohort’s (Kartal Germany) real taxonomic profiles down to the most shallowly sequenced cohort’s (Matsukawa) actual per-sample depth distribution, comparing the resulting simulated richness against Matsukawa’s own. PDAC clinical stage was tested for a dose-response relationship with the nine fecal Table 3 features by Spearman correlation, within the one cohort with staged clinical annotation (Kartal Spain): first restricted to staged PDAC cases only (stage 1–4), then across the full control-to-stage-4 severity gradient, with per-group medians compared to distinguish a genuine monotonic trend from a control-versus-any-PDAC step change. Host covariates (age, sex, smoking status, diabetes, and obesity), available only for Kartal Spain among the cohorts reanalyzed here, were tested by ordinary least squares regression of each candidate feature’s CLR-transformed abundance on PDAC status plus the full covariate panel (complete-case analysis), comparing the PDAC-status coefficient and its significance before and after adjustment. This model was then extended with self-reported antibiotic use and probiotic use (each recorded in the source questionnaire as ever having been taken in the past five years), use of any heartburn or acid-regurgitation medication, and regular metformin use, and repeated in participants reporting no heartburn medication and in participants reporting no antibiotic use. The leave-one-project-out analyses were additionally repeated after DEBIAS-M processing-bias correction (Supplementary Methods), and the DNA extraction method of each source study was recorded from its publication.

### Transportability assessment using PDAC-only cohorts

Case-control-trained Random Forest models were used to score cohorts of PDAC patients with no internal non-cancer comparator, which were not used for model training or testing. Predicted probabilities were compared against the classification threshold maximizing Youden’s J statistic on the pooled LOPO predictions from the corresponding case-control analysis. For Chung et al., whose BioProject is shared with an earlier publication, the saliva runs of patients with an ICD-10 code for pancreatic cancer (C25.x) were used; histology is not recorded, and one patient coded C25.4 (endocrine pancreas) and the second run of one patient sequenced twice were removed (Table 1).

### Cross-technology replication test

For each taxon or pathway passing the prevalence filter, a per-study Mann-Whitney U test (PDAC versus control) was applied to CLR-transformed abundance, with effect size reported as the common-language effect size (the probability that a random PDAC value exceeds a random control value) and Benjamini-Hochberg false-discovery-rate correction within each study (q < 0.10). Computing every effect inside a single study makes this test robust to processing bias that is uniform within a study, because such bias shifts that study’s cases and controls together and so cannot create a within-study case-control difference; no between-study correction was therefore applied before testing. It does not protect against bias that is itself associated with case status within a study, as in the cohort excluded here because its case/control split coincided with its sequencing runs. The test was applied to three 16S and five WGS fecal datasets (eight cohort-technology datasets total) and, separately, to four 16S and three WGS salivary datasets (seven cohort-technology datasets total, excluding the PDAC-only Matsukawa saliva arm). Two fecal cohorts (Kartal Spain, Nagata) and one salivary cohort (Nagata) contributed both a 16S and a WGS dataset from the same recruited patients, confirmed directly via shared BioProject sample accessions (below); these eight and seven datasets therefore provide six cohort-level estimates per body site (six independently recruited cohorts for feces, five independent studies for saliva; see below), not eight or seven. The Nagata BioProject (PRJNA832909) contains only the Japanese cohort of Nagata et al.: all 278 fecal and 282 salivary samples are labeled Japan (feces: 43 PDAC and 235 controls; saliva: 47 PDAC and 235 controls), so no Kartal participants are present in the Nagata datasets analyzed here. Kartal’s saliva 16S and WGS datasets were confirmed to be disjoint patient groups and are kept as two separate estimates, but both come from the same study in Spain, so the saliva analysis rests on five independent studies. Taxon and pathway identity across sequencing modalities was matched by name after normalizing nomenclature conventions. This was supplemented by a small dictionary mapping six provisional SILVA genus-level clade labels to the currently accepted genus name already present in the WGS vocabulary (for example, *Escherichia_Shigella* to *Escherichia*, since *Shigella* is phylogenomically nested within *Escherichia* coli^48^ and the two are not reliably distinguishable by 16S rRNA sequence alone^49^, and *Clostridium_sensu_stricto_1* to *Clostridium*). This is a label harmonization between two nomenclature systems for what 16S rRNA sequencing cannot itself resolve as separate taxa, not a merging of biologically distinct organism groups. A reproducibility score was defined for each feature as the proportion of tested cohort-technology datasets that were both individually significant and consistent with the cross-study majority direction of effect. This unweighted score treats small and large cohorts as equally informative, so an inverse-variance-weighted pooled effect size was also computed in parallel (Hedges’ g per cohort-technology dataset, combined by DerSimonian-Laird random-effects meta-analysis, which also incorporates between-study variance into the weights). Cross-modality direction-of-association agreement was defined separately from this reproducibility score: for each taxon or pathway, the majority direction of effect was determined independently within the 16S-only datasets and within the WGS-only datasets, and agreement was the proportion of taxa or pathways, among those testable in both modalities, for which these two majority directions matched. Cross-modality correlation of effect-size magnitude was the Pearson correlation, across the same testable taxa and pathways, between the pooled Hedges’ g obtained from the 16S-only datasets and the pooled Hedges’ g obtained from the WGS-only datasets. A repeated-downsampling analysis (500 iterations per cohort, resampled to N of approximately 50 with the case:control ratio preserved) assessed robustness at reduced sample size. As a sensitivity check, because DerSimonian-Laird intervals can be too narrow when few studies are pooled^34^, the Table 3 features were re-pooled using restricted maximum-likelihood (REML) tau² estimation with a Knapp-Hartung small-sample correction^50^ (t-distribution, k-1 degrees of freedom), although with fewer than ten studies the between-study variance itself is estimated imprecisely^33^. The same features were additionally re-pooled under two corrections for this cohort-level non-independence: first, collapsing each paired cohort’s 16S and WGS estimates into one fixed-effect inverse-variance-weighted estimate before pooling across cohorts, a collapse that treats a cohort’s two technologies as independent and therefore understates the combined estimate’s variance; second, as an explicit sensitivity check, repeating that cohort-level pooling using only the 16S, or only the WGS, estimate for each paired cohort (Results). Pooled *P* values reported in Results and Discussion for individual taxa and pathways are restricted to the features summarized in Table 3 and to *Escherichia*, which was examined separately after nomenclature harmonization. The Table 3 features were selected after the per-study, BH-FDR-corrected replication and cross-modality analysis above: fecal genera and pathways tested in at least six datasets with a reproducibility score of at least 0.6 and, because no salivary taxon met that criterion, the three salivary taxa with the smallest pooled *P* values among those tested in at least six datasets. Because that selection step is not itself corrected for the number of features screened, the cohort-level pooling was additionally repeated for every feature testable in at least six datasets, the same eligibility rule and the same testing universe as the selection used , and a Benjamini-Hochberg correction applied within each of the four screens and across all four together (Results, Supplementary Table 7). The three salivary taxa were selected by their pooled P value, so for them the uncorrected pooled P value remains descriptive and the corrected q value is the informative quantity.

### Same-patient cross-technology concordance

In two independent research groups, Kartal et al. and Nagata et al., 16S and shotgun metagenomic sequencing runs were deposited under the same BioProject accession and shared patient identifiers. For every pairable sample, we confirmed directly against the repositories’ own accession metadata (ENA sample_accession for Kartal, NCBI BioSample for Nagata) that the paired 16S and WGS runs share the identical sample accession, not merely the same patient identifier, confirming a true same-specimen comparison in all three cohort-body-site combinations, including saliva. For each concordant cohort, both modalities were independently prevalence-filtered and CLR-transformed, restricted to genus- and family-level taxa passing the filter in both modalities, and Spearman-correlated three ways: per-taxon (across paired patients), per-patient (across shared taxa), and pooled (every patient-by-taxon pair combined). A 95% confidence interval for each median rho was obtained by nonparametric bootstrap (5000 resamples, with replacement, of the taxa for the per-taxon median and of the patients for the per-patient median).

### Cohort and technology barriers, multiplicity and interval estimation

To compare the cohort and the technology barrier on one scale, the cohorts whose patients were profiled with both technologies were split into disjoint halves 20 times (stratified on case/control status). For each split and each training technology a Random Forest was fitted on one half, with the settings above, and applied to four test sets: the held-out half in the training technology, the same held-out patients’ profiles in the other technology, every other cohort of that body site in the training technology, and every other cohort in the other technology. Cohorts sharing patients with the training cohort were excluded as between-cohort test sets. Features were the genus- and family-level taxa whose names match across technologies after the harmonization above; the prevalence filter was fitted on the training half and the centered-log-ratio transform applied separately to training and test matrices. Means are taken within test cohort before averaging across test cohorts, so that arms with more test sets are not weighted more heavily. For the within-patient comparison of body sites, a classifier trained on the other cohorts of one body site was applied to the matched patients’ samples at that site, and the two resulting areas compared with DeLong’s test for two correlated ROC curves, the curves being correlated because the patients and labels are identical. Patients were matched across body sites by host_subject_id after removing the body-site tag; for Kartal Spain the two sites carry the same identifier, whereas for Nagata the identifier embeds the body site, so the match relies on its numbering. That correspondence was tested against the deposited BioSample records, which carry host sex, host age band and disease status independently of the identifier: all 278 pairs formed this way agree on all three fields, whereas numbering assigned independently at the two sites would be expected to agree on sex in about half of them (50.4% from the observed sex distribution). Confidence intervals for each held-out cohort’s ROC-AUC are DeLong intervals computed on the logit scale; where a fold separates the classes perfectly the variance is zero and no interval is defined. For the multiplicity assessment the cohort-level pooling described above was repeated for every feature testable in at least six datasets and a Benjamini-Hochberg correction applied within each of the four screens and across all of them together; for the leave-one-cohort-out assessment each independent cohort was dropped in turn and the pooling repeated.

### Model interpretation

Feature importance for the case-control-trained Random Forest models (Supplementary Table 3) was assessed with SHAP (TreeExplainer) computed on a single model refit on the full pooled dataset for each body site and feature block.

### Statistical software

Analyses used Python 3.13.13 with scikit-learn 1.9.0, scikit-bio 0.7.3, shap 0.52.0, scipy 1.17.1, statsmodels 0.14.6, PyMARE 0.0.13, pandas 3.0.3, numpy 2.4.6, matplotlib 3.10.9, and pyarrow 24.0.0 (DEBIAS-M was run in a Python 3.12 environment and in this one; Supplementary Methods); every stochastic step used a fixed random seed, so the reported values are reproducible with these versions. Unless stated otherwise the seed was 123; the 500-iteration downsampling added to it a fixed offset derived from the cohort, technology and feature names, the 5000-resample bootstrap used seed 20260930, and DEBIAS-M used the seed sequence given in the Supplementary Methods. Sequence processing used QIIME2 (amplicon distribution 2026.1) with cutadapt (5.1), DADA2, and PICRUSt2 (2.6.2) for 16S data, and KneadData (0.12.0), MetaPhlAn (4.1.1), and HUMAnN (3.9) for WGS data. All hypothesis tests were two-sided.

### Ethics declaration

This study is a secondary reanalysis of previously published, publicly deposited, de-identified sequencing data; no new human participants were recruited and no new biological samples were collected for this work. Ethical approval and participant consent for the original collection of each sample are described in the source publications cited in Table 1.

### Use of artificial intelligence tools

A generative AI assistant (Claude Sonnet 5 and Claude Opus 5, Anthropic) was used throughout this work, through Claude Code and the Claude desktop application. It supported four tasks: writing, refactoring and documenting the analysis code; harmonizing cohort metadata and preparing the feature tables from the deposited sequencing outputs; cross-checking the screening record, the numerical results quoted in the text and the reference list against their primary sources; and language editing, structuring and drafting of manuscript text, which the authors then revised. The study question, the eligibility criteria, the analysis plan, the interpretation of the results and all conclusions are the authors’ own. The assistant was not used to generate hypotheses, results or conclusions, and no data, figure or citation originates from it: every figure and table in this paper is produced by the released code run on the public sequence data described in Methods, every numerical statement was checked against the saved analysis outputs, and every reference was checked against the primary record. The authors directed the work, reviewed all code, outputs and text, and are fully accountable for the originality, accuracy and integrity of the content. The assistant is not an author.

### Data Availability

All sequence data analyzed in this study are publicly available from the International Nucleotide Sequence Database Collaboration (NCBI SRA, EBI ENA and DDBJ) and from the Genome Sequence Archive of the China National Center for Bioinformation, under the BioProject and study accessions listed in Table 1: PRJNA832909, PRJNA804264, PRJNA595787, PRJNA549488, PRJEB38625, PRJNA558364, PRJDB20380, PRJCA048710, PRJEB42013, PRJNA665854, and PRJNA1083602/PRJNA1083779. The cohort that was excluded after processing and analyzed only in a sensitivity check (PRJNA1162657) is also public. All candidate studies that were screened, with their accessions, are listed in Supplementary Table 13. The harmonized sample metadata, processed microbial abundance tables, intermediate analytical results, and source data underlying the figures and tables will be made publicly available through Zenodo at the time of submission of this manuscript to a peer-reviewed journal.

### Code Availability

The complete analysis pipeline, including metadata harmonization, feature-table construction, compositional preprocessing, cross-validation, cross-technology replication analyses, and figure generation, will be publicly released through GitHub and archived on Zenodo at the time of submission of this manuscript to a peer-reviewed journal. The repository will include the software requirements and instructions necessary to reproduce the reported analyses.

## Author Contributions

K.P. conceived and designed the study, performed the bioinformatic analyses, and prepared the original manuscript draft. M.K. contributed to study conception and methodological design, conducted bioinformatic analyses, and co-wrote the manuscript. D.C.-L. contributed to study conceptualization, provided scientific input, and critically revised the manuscript. K.S.-Ż. provided clinical and scientific expertise, contributed to study conception, and reviewed and edited the manuscript. W.M. contributed to study conceptualization, provided clinical and scientific input, and critically reviewed the manuscript. I.Ł. contributed to study conceptualization, provided clinical and scientific input, supervised the project, and critically revised the manuscript.

All authors read and approved the final manuscript.

## Supplementary Information

### Supplementary Figures

**Supplementary Fig. 1.**
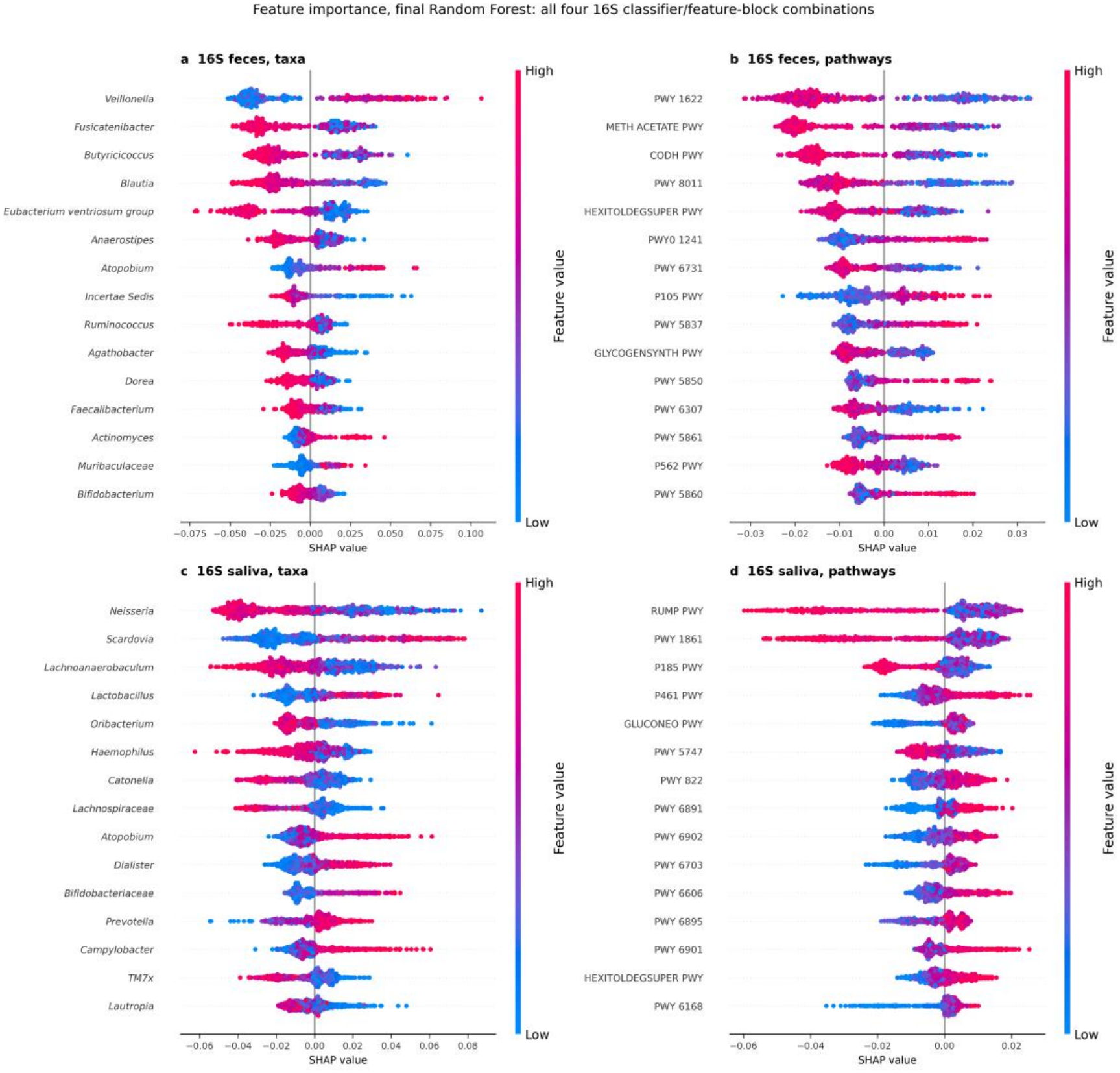
Feature importance, final Random Forest, all four 16S classifier/feature-block combinations: (a) feces, taxa; (b) feces, pathways; (c) saliva, taxa; (d) saliva, pathways. SHAP (SHapley additive exPlanations) beeswarm plots, top 15 features per panel by mean absolute SHAP value; panels a and c are the full distribution underlying the taxa rankings in Supplementary Table 3. Each point is one sample; its position on the horizontal axis gives that sample’s SHAP value (its contribution to the model’s predicted probability of PDAC for that sample), and its color gives that sample’s centered-log-ratio-transformed relative abundance for the taxon or pathway in that row, from low (blue) to high (red). Pathway identifiers (b, d) follow the PICRUSt2/MetaCyc convention (hyphens rendered as spaces). Incertae Sedis (panel a) denotes an ambiguous SILVA genus-level placeholder reused independently at many unrelated phylogenetic positions and is not resolvable to one specific family (Supplementary Table 3).

**Supplementary Fig. 2.**
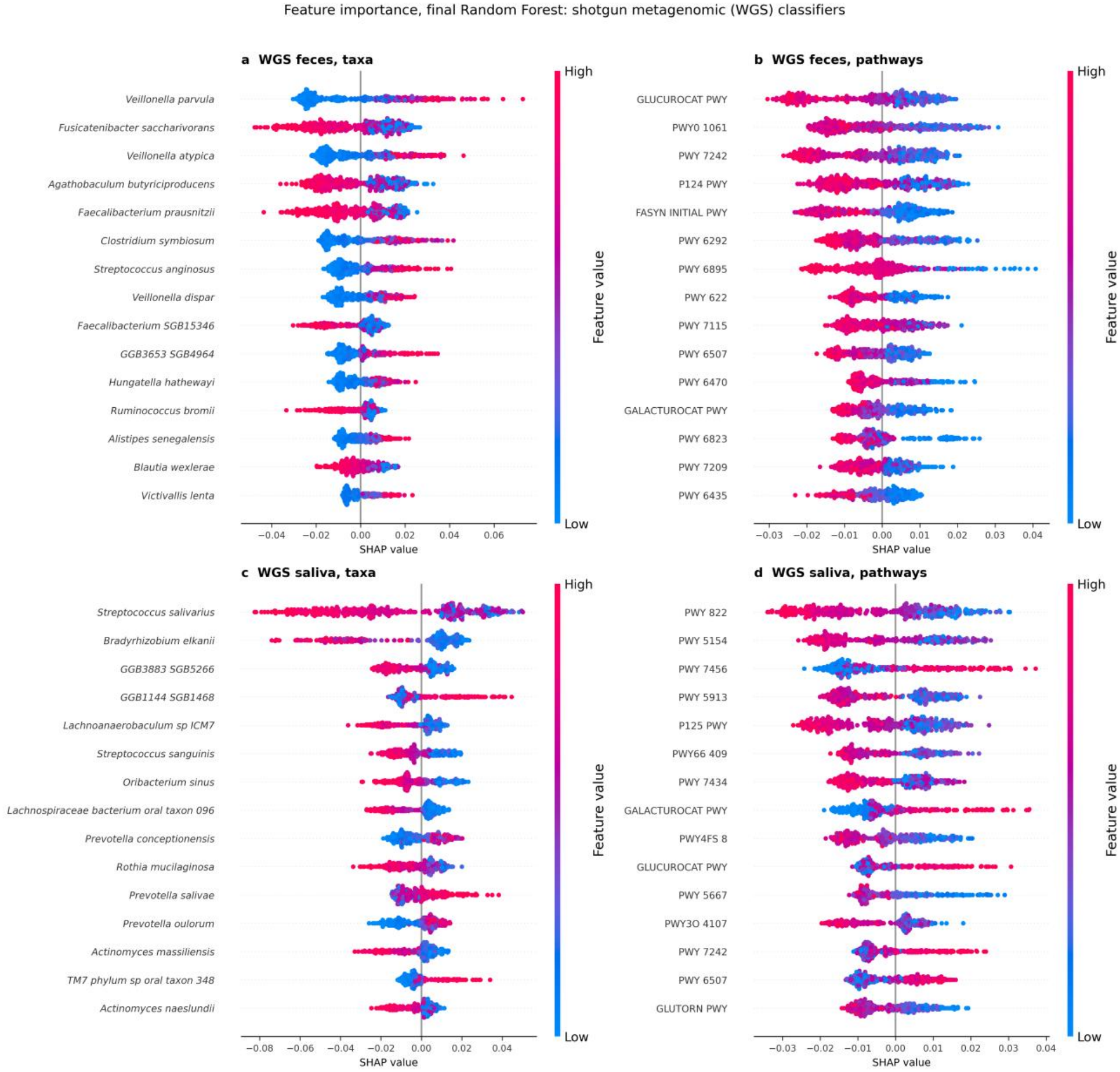
*Feature importance, final Random Forest, all four shotgun metagenomic (WGS) classifiers: (a) feces, taxa (species level); (b) feces, pathways; (c) saliva, taxa (species level); (d) saliva, pathways. Unnamed species-level clades (GGB/SGB identifiers) are MetaPhlAn4 SGB-resolved taxa without an assigned binomial name, not a labeling artifact. Same SHAP beeswarm convention as Supplementary Fig. 1. The second-ranked salivary species in (c)*, Bradyrhizobium elkanii, *was detected only in the Nagata cohort (148 of 282 samples) and belongs to a genus reported among common reagent-associated contaminants (Supplementary Reference 2); we did not test whether this feature reflects contamination, taxonomic misassignment or biology, so it should be interpreted with caution*.

**Supplementary Fig. 3.**
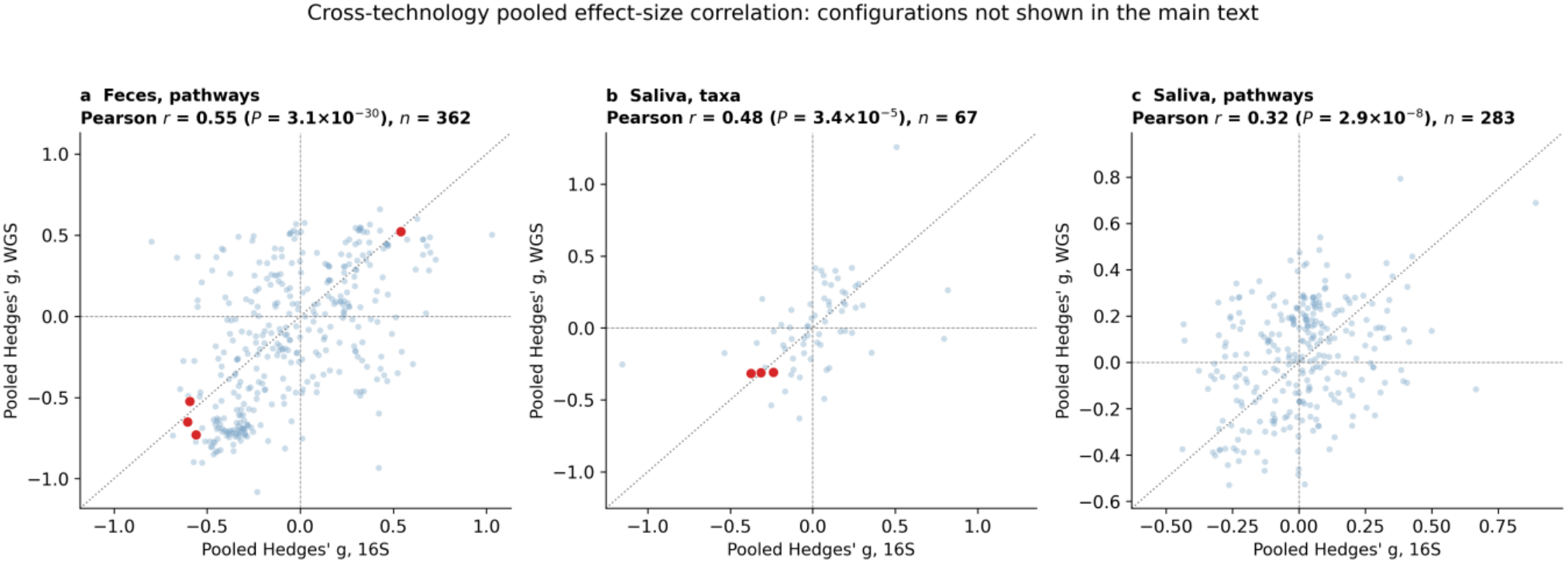
Cross-technology pooled effect-size (Hedges’ g) correlation, configurations not shown as a main-text figure (main Fig. 2 shows fecal genus/family taxa): (a) fecal pathways; (b) salivary taxa; (c) salivary pathways. Red points in (a, b) mark the selected Table 3 candidates for that body site/feature-block combination; no such salivary pathway reached the same cross-cohort consistency as the fecal cobalamin-biosynthesis pathway, so none is highlighted in (c).

**Supplementary Fig. 4.**
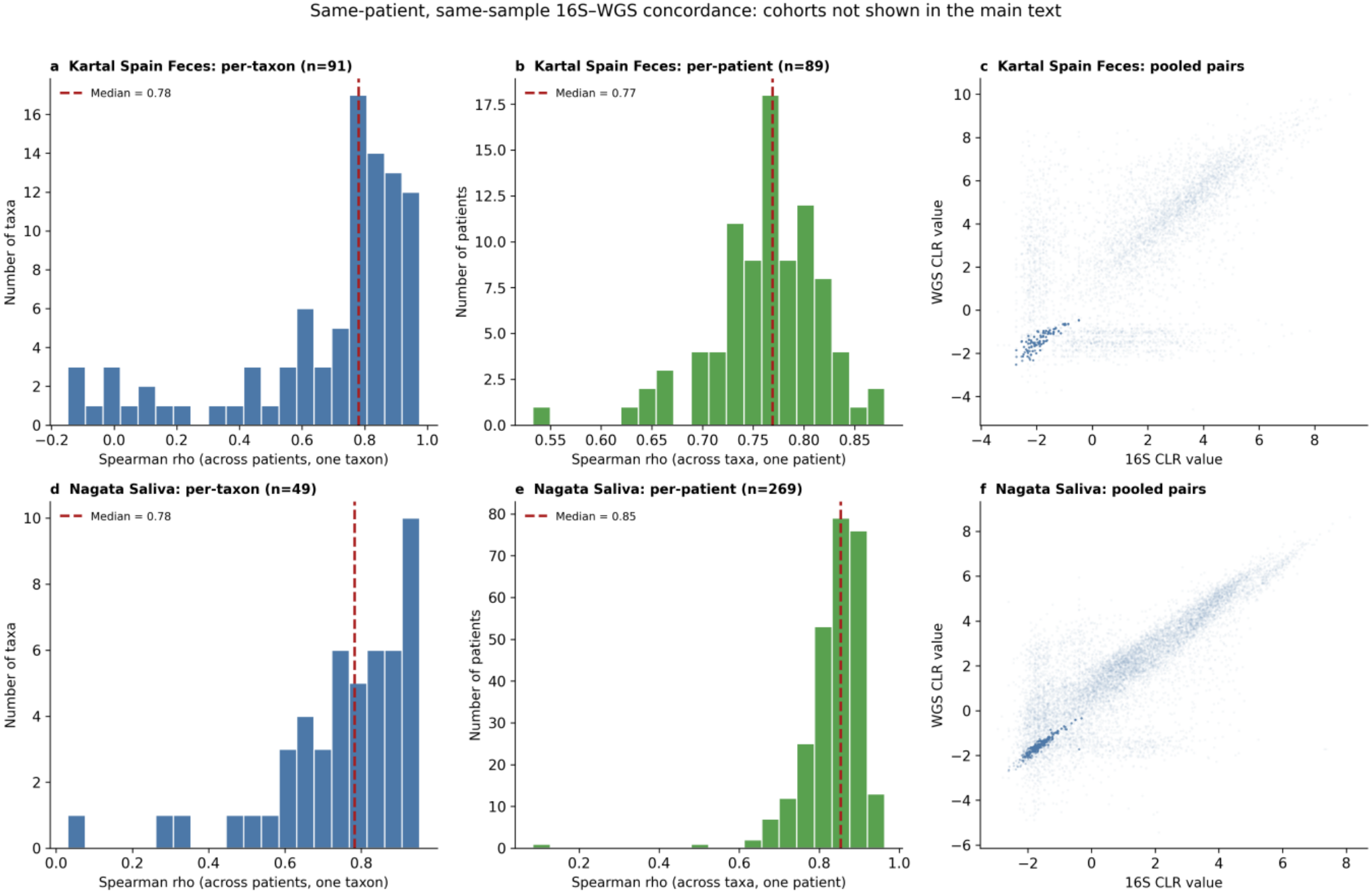
Same-patient, same-sample 16S-versus-WGS concordance, cohort/site combinations not shown as a main-text figure (main Fig. 3 shows Nagata feces, the largest paired N): (a-c) Kartal Spain feces; (d-f) Nagata saliva. Panels a and d (per-taxon distribution), b and e (per-patient distribution), and c and f (pooled scatter, context only) follow the same convention as main Fig. 3. Kartal saliva is not shown here because its 16S and WGS arms were confirmed to be disjoint patient batches (main text).

**Supplementary Fig. 5.**
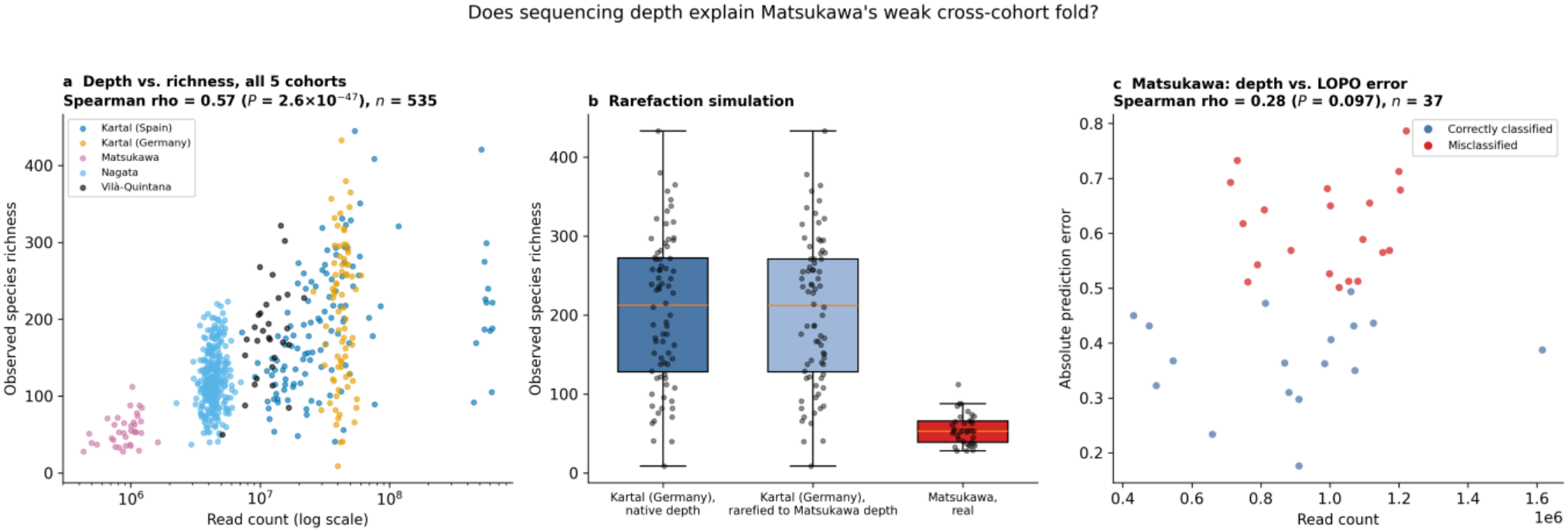
Does sequencing depth explain Matsukawa’s weak cross-cohort fold? (a) Observed species richness versus read depth, all 535 WGS fecal samples with a taxonomic profile across 5 cohorts (before the exclusions that give the analytic n = 519 of Table 1: 13 Kartal Spain duplicate-patient reruns and 3 Nagata samples without HUMAnN output); Matsukawa sits at the bottom of both axes. (b) Multinomial rarefaction of Kartal Germany’s real profiles down to Matsukawa’s actual depth distribution does not reproduce Matsukawa’s real richness, indicating depth alone is not sufficient to explain it. (c) Within Matsukawa’s own held-out fold, per-sample depth does not predict which samples are misclassified.

**Supplementary Fig. 6.**
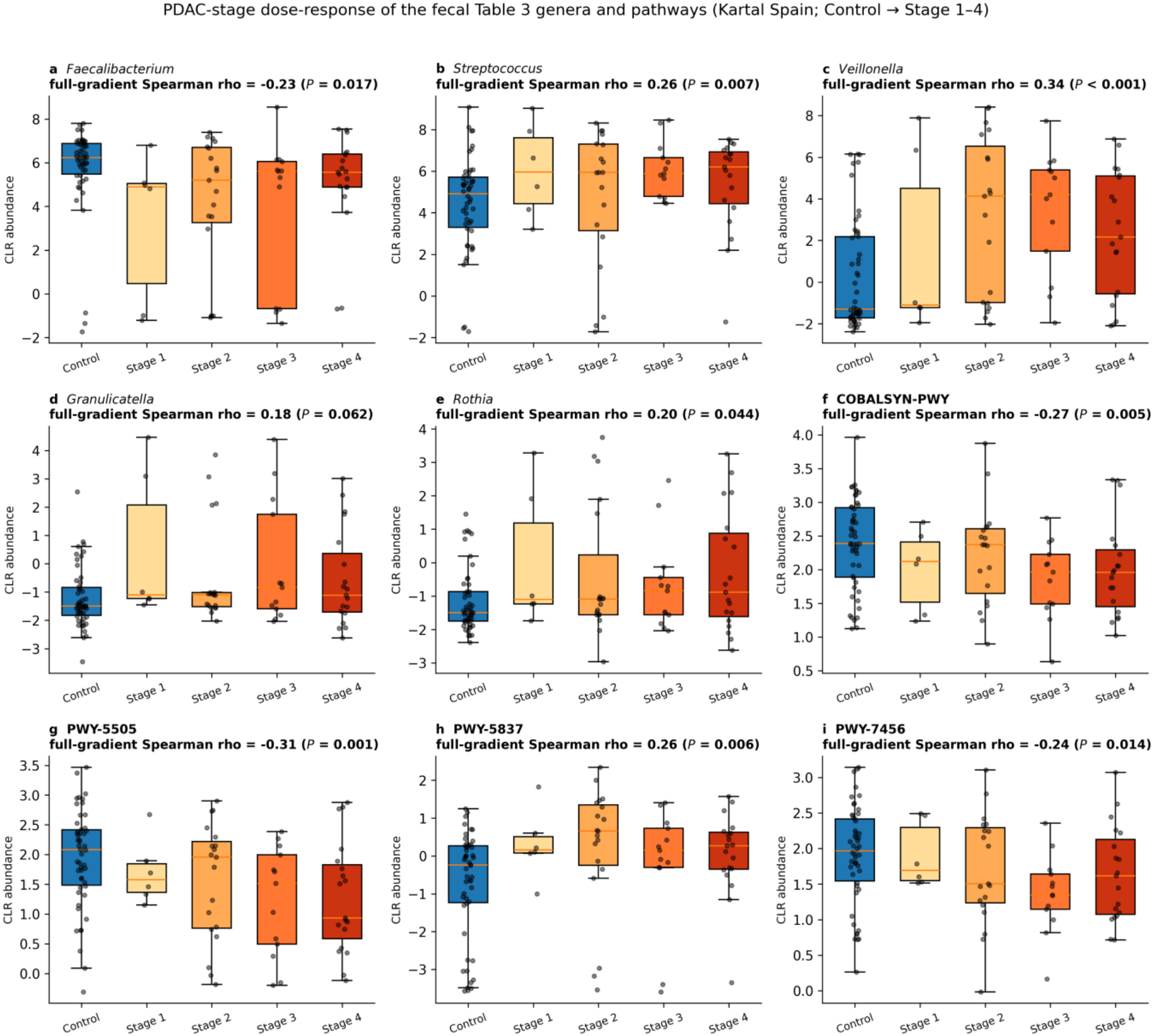
PDAC-stage dose-response for the five fecal Table 3 taxa (a-e) and four fecal Table 3 pathways (f-i), Kartal Spain feces, the one cohort with staged clinical covariates (Control, n = 50; Stage 1 –4, n = 57 combined). Several features reach nominal significance across the full Control-to-Stage-4 gradient, but per-group medians show this is driven by the control-versus-any-PDAC step rather than a genuine monotonic severity trend (for example, Veillonella in panel c rises at Stage 2 then falls by Stage 4), a negative result for a dose-response argument, reported as such, not a confirmation.

**Supplementary Fig. 7.**
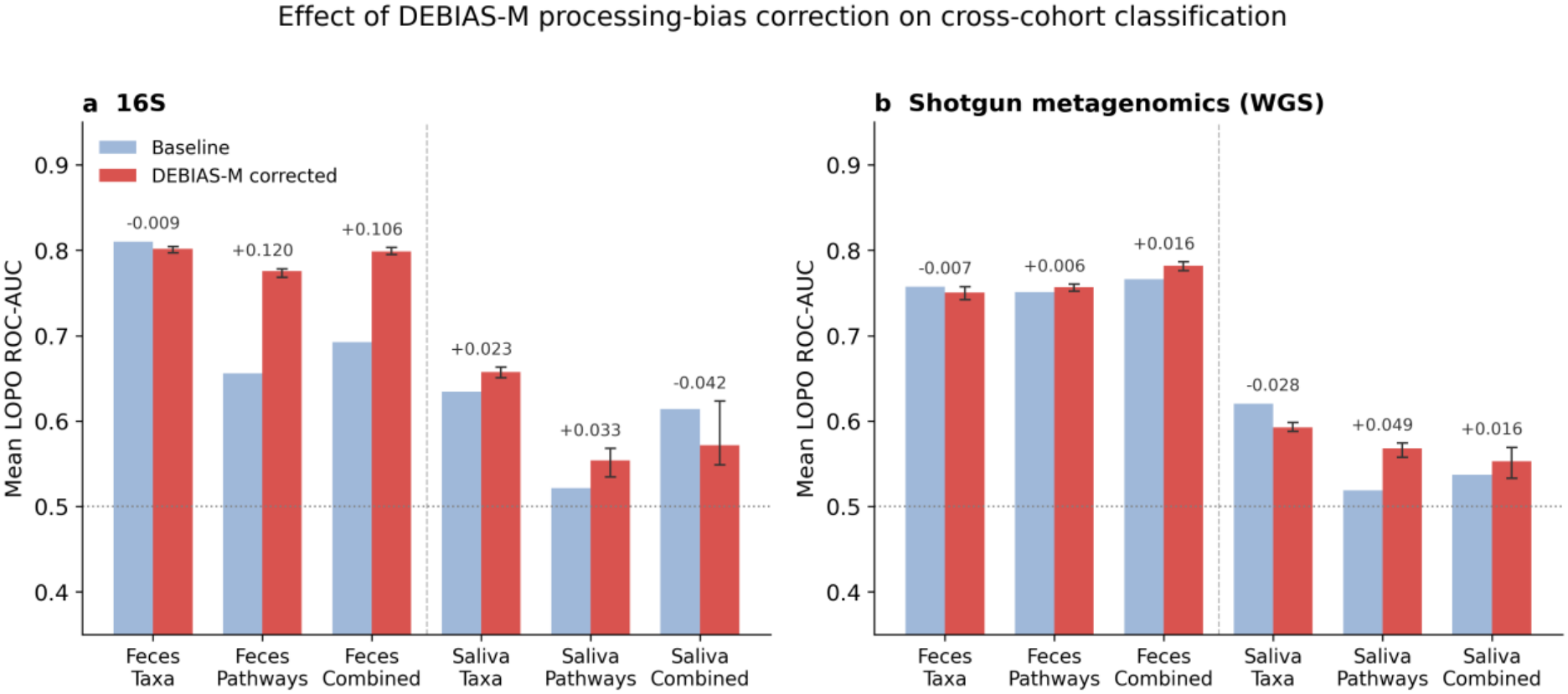
Effect of DEBIAS-M processing-bias correction on cross-cohort classification. Mean leave-one-project-out (LOPO) Random Forest ROC-AUC before (baseline) and after applying DEBIAS-M processing-bias correction^35^, for (a) 16S and (b) shotgun metagenomic (WGS) data, across both body sites and all three feature blocks. DEBIAS-M was applied transductively, given the held-out project’s unlabeled features at fit time but never its labels, matching both its own published leave-one-study-out benchmark design and this study’s existing LOPO cross-validation. Numbers above each bar pair give the change in mean ROC-AUC (DEBIAS-M minus baseline); error bars on the corrected bars give the range over 10 seeded DEBIAS-M repeats; the dotted line marks chance-level performance (ROC-AUC = 0.5). Full method in Supplementary Methods.

### Supplementary Tables

**Supplementary Table 1.** Mean leave-one-project-out (LOPO) cross-validation performance, 16S saliva (4 cohorts) and feces (3 cohorts).

| **Body site** | **Model** | **Feature block** | **Mean ROC-AUC** | **Mean PR-AUC** |
|---|---|---|---|---|
| Saliva | Random Forest | Taxa | 0.634 | 0.599 |
| Saliva | Random Forest | Pathways | 0.522 | 0.539 |
| Saliva | Random Forest | Combined | 0.614 | 0.593 |
| Saliva | L1 logistic regression | Taxa | 0.592 | 0.561 |
| Saliva | L1 logistic regression | Pathways | 0.651 | 0.561 |
| Saliva | L1 logistic regression | Combined | 0.624 | 0.549 |
| Feces | Random Forest | Taxa | 0.810 | 0.686 |
| Feces | Random Forest | Pathways | 0.656 | 0.620 |
| Feces | Random Forest | Combined | 0.692 | 0.646 |
| Feces | L1 logistic regression | Taxa | 0.704 | 0.619 |
| Feces | L1 logistic regression | Pathways | 0.610 | 0.586 |
| Feces | L1 logistic regression | Combined | 0.651 | 0.576 |

**Supplementary Table 2.**
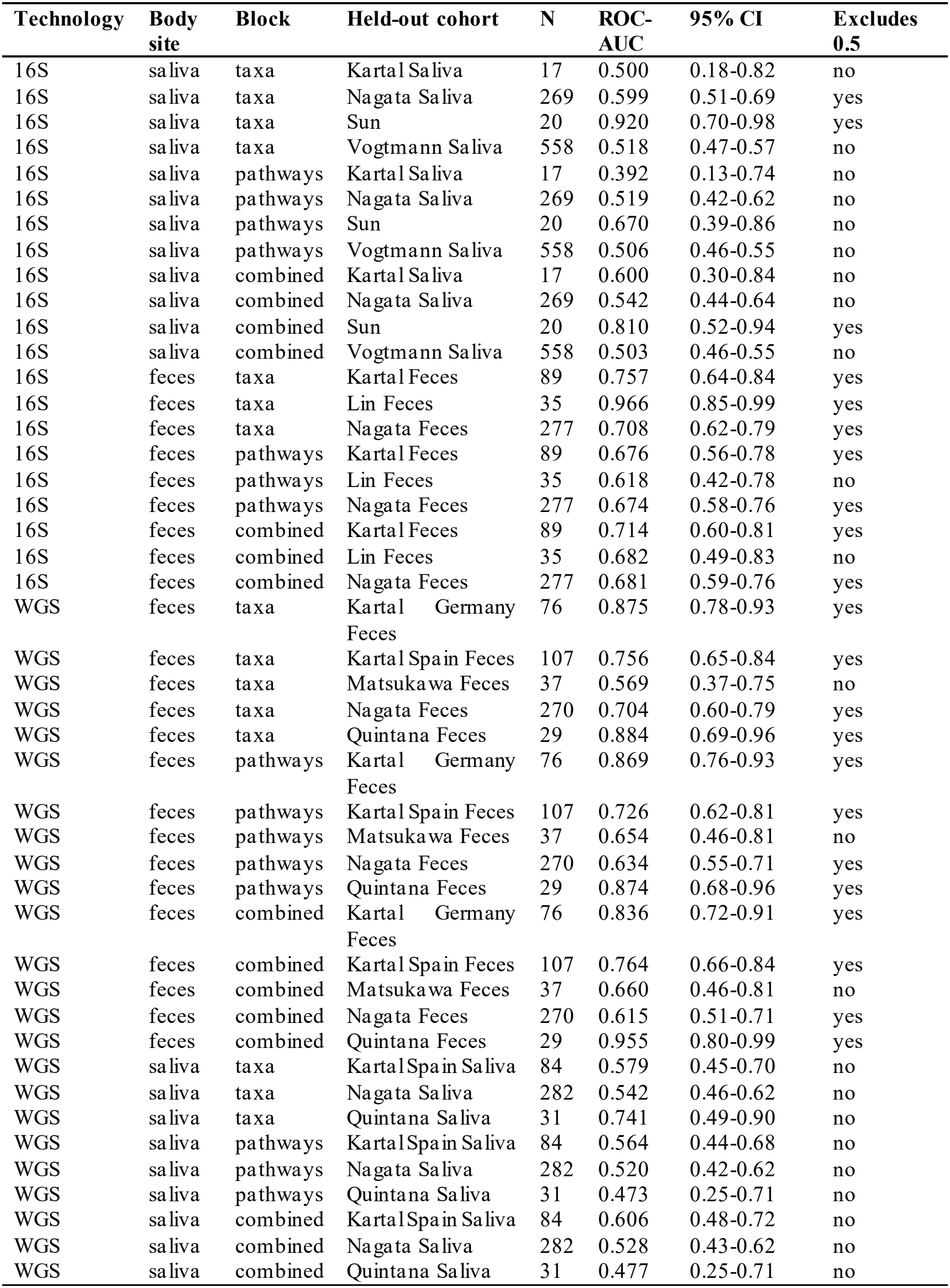
DeLong 95% confidence intervals for the ROC-AUC of every held-out cohort in the four leave-one-project-out analyses. Intervals are computed on the logit scale, so they cannot fall outside [0, 1], and are analytic asymptotic intervals rather than bootstrap intervals, so no random seed is involved. 19 of 24 fecal folds exclude 0.5 against 3 of 21 salivary folds. Where a fold separates the classes perfectly the DeLong variance is zero and no interval is defined.

**Supplementary Table 3.** Top 10 taxa by SHAP importance, final Random Forest, 16S taxa feature block.

| **Rank** | **Saliva (16S, top taxa)** | **Feces (16S, top taxa)** |
|---|---|---|
| 1 | *Neisseria* | *Veillonella* |
| 2 | *Scardovia* | *Fusicatenibacter* |
| 3 | *Lachnoanaerobaculum* | *Butyricicoccus* |
| 4 | *Lactobacillus* | *Blautia* |
| 5 | *Oribacterium* | *Eubacterium ventriosum* group |
| 6 | *Haemophilus* | *Anaerostipes* |
| 7 | *Catonella* | *Atopobium* |
| 8 | *Lachnospiraceae* (family) | Incertae Sedis (ambiguous SILVA placeholder, not resolvable to one family) |
| 9 | *Atopobium* | *Ruminococcus* |
| 10 | *Dialister* | *Agathobacter* |

**Supplementary Table 4.** Effect of the two cohorts excluded after processing on cross-cohort classification. Each cell gives the mean leave-one-project-out ROC-AUC with the cohort omitted and, after the arrow, with it included. Neither cohort was excluded because of these effects: one was excluded because its case/control label rested on an undocumented sample-alias convention, the other because case/control status was completely confounded with sequencing run (Methods). Including the label-unverifiable cohort also moved the 16S saliva taxa decision threshold from 0.75 to 0.36, raising the share of Tan et al. and Chung et al. samples scored above it from 0% to 95% and from 0% to 79% while leaving Sawada et al. unchanged at 29%.

| **Excluded cohort** | **Model and body site** | **Taxa** | **Pathways** | **Combined** |
|---|---|---|---|---|
| Label unverifiable | Random Forest, 16S saliva | 0.634 → 0.602 | 0.522 → 0.555 | 0.614 → 0.566 |
| Label unverifiable | Random Forest, 16S feces | 0.810 → 0.803 | 0.656 → 0.653 | 0.692 → 0.728 |
| Label unverifiable | L1-logistic, 16S saliva | 0.592 → 0.563 | 0.651 → 0.671 | 0.624 → 0.634 |
| Label unverifiable | L1-logistic, 16S feces | 0.704 → 0.748 | 0.610 → 0.585 | 0.651 → 0.687 |
| Batch-confounded | Random Forest, 16S feces | 0.810 → 0.801 | 0.656 → 0.668 | 0.692 → 0.695 |
| Batch-confounded | L1-logistic, 16S feces | 0.704 → 0.733 | 0.610 → 0.677 | 0.651 → 0.681 |

**Supplementary Table 5.** Within-cohort repeated stratified k-fold cross-validation performance (Random Forest), by feature block. Repeated stratified 5-fold cross-validation within each of the two smallest 16S salivary case-control cohorts (the same fixed seed used throughout, 123; repeat count scaled to cohort size, 3 repeats for Kartal_Saliva and 2 for Sun_Saliva), reported separately for each feature block; reads unclassified at every taxonomic rank were excluded from the taxa and combined blocks, as in the cross-cohort analyses. This benchmark requires no cross-study transfer and estimates achievable classification performance in the absence of any cross-cohort batch effect; see main text Results for the cross-cohort (leave-one-project-out) comparison that is this study’s principal evidence.

| **Cohort** | **Feature block** | **N** | **Mean ROC-AUC** | **Mean PR-AUC** | **CV design** |
|---|---|---|---|---|---|
| Kartal_Saliva | Taxa | 17 | 0.789 | 0.928 | 5-fold × 3 repeats |
| Kartal_Saliva | Pathways | 17 | 0.811 | 0.943 | 5-fold × 3 repeats |
| Kartal_Saliva | Combined | 17 | 0.811 | 0.943 | 5-fold × 3 repeats |
| Sun_Saliva | Taxa | 20 | 0.800 | 0.867 | 5-fold × 2 repeats |
| Sun_Saliva | Pathways | 20 | 0.800 | 0.883 | 5-fold × 2 repeats |
| Sun_Saliva | Combined | 20 | 0.863 | 0.900 | 5-fold × 2 repeats |

**Supplementary Table 6.**
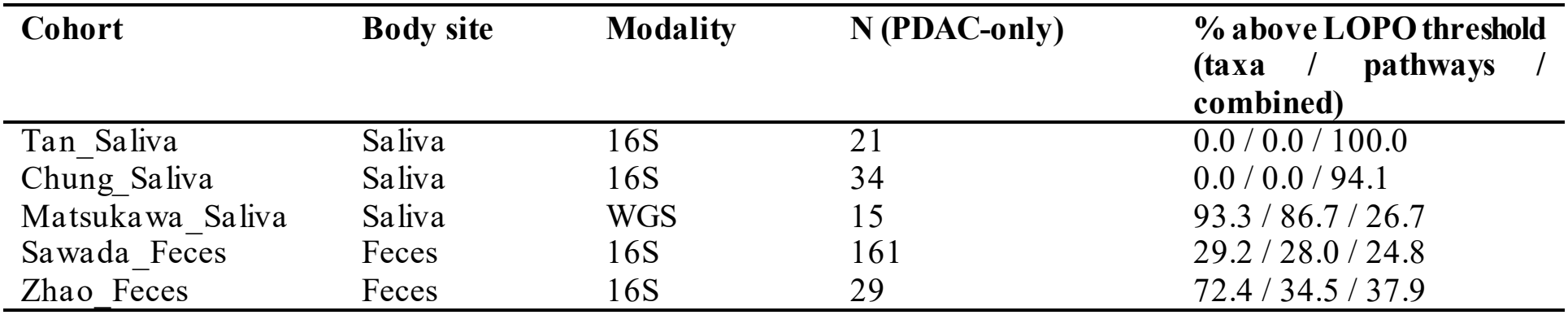
PDAC-only score transportability, final case-control-trained Random Forest, by feature block (taxa / pathways / combined). Cells give the percentage of PDAC-only samples scoring above the Youden-index threshold derived from the pooled LOPO predictions of the same block; that threshold differs between blocks (16S saliva: 0.75 for taxa, 0.74 for pathways, 0.33 for combined).

**Supplementary Table 7.** Multiplicity and leave-one-cohort-out robustness of the 13 selected features (the 12 in Table 3 and Escherichia). Pooled P is the cohort-level REML/Knapp-Hartung P value reported in the main text and k the number of independent cohort-level estimates available for that feature, which varies with how many cohorts could test it. The q values apply a Benjamini-Hochberg correction to the same cohort-level pooling run for every feature testable in at least six datasets, the eligibility rule used to select the feature, within each of the four screens (740 features in total) and across all four together. The last two columns repeat the pooling with each independent cohort dropped in turn.

| **Feature** | **Screen** | **k** | **Pooled P** | **q within screen** | **q all screens** | **P range, one cohort dropped** | **Still P < 0.05** |
|---|---|---|---|---|---|---|---|
| Faecalibacterium | Feces, taxa | 6 | 9.4×10<sup>−5</sup> | 0.008 | 0.069 | 1.7×10<sup>−4</sup>-0.001 | 6/6 |
| Streptococcus | Feces, taxa | 6 | 0.004 | 0.028 | 0.091 | 0.001-0.067 | 4/6 |
| Veillonella | Feces, taxa | 6 | 0.007 | 0.036 | 0.097 | 0.003-0.029 | 6/6 |
| Granulicatella | Feces, taxa | 5 | 2.4×10<sup>−4</sup> | 0.010 | 0.088 | 7.6×10<sup>−4</sup>-0.002 | 5/5 |
| Rothia | Feces, taxa | 4 | 3.7×10<sup>−4</sup> | 0.010 | 0.091 | 0.002-0.007 | 4/4 |
| Escherichia | Feces, taxa | 6 | 0.033 | 0.098 | 0.131 | 0.026-0.071 | 3/6 |
| COBALSYN-PWY | Feces, pathways | 6 | 0.006 | 0.066 | 0.097 | 0.005-0.026 | 6/6 |
| PWY-5505 | Feces, pathways | 6 | 0.047 | 0.107 | 0.159 | 0.012-0.119 | 1/6 |
| PWY-5837 | Feces, pathways | 6 | 0.007 | 0.066 | 0.097 | 0.007-0.037 | 6/6 |
| PWY-7456 | Feces, pathways | 6 | 0.009 | 0.066 | 0.097 | 0.004-0.047 | 6/6 |
| Neisseria | Saliva, taxa | 6 | 0.006 | 0.070 | 0.097 | 0.005-0.045 | 6/6 |
| Haemophilus | Saliva, taxa | 6 | 0.007 | 0.070 | 0.097 | 0.005-0.050 | 6/6 |
| Lachnoanaerobaculum | Saliva, taxa | 6 | 0.002 | 0.070 | 0.091 | 0.004-0.014 | 6/6 |

**Supplementary Table 8.** Individual comparisons behind Figure 4. Each row is one source cohort, training technology and test cohort, averaged over the 20 patient splits. For the technology barrier the two areas come from the same training set and the same test cohort and differ only in the technology of the test profiles, so the cost is a paired difference; for the cohort barrier the reference is the held-out half of the source cohort and the crossed value a different cohort, so the two test sets are different people and the cost is not paired. Technology cost: 8 comparisons, median +0.031, range -0.024 to +0.048. Cohort cost: 17 comparisons, median +0.119, range -0.184 to +0.284, with per-source medians +0.138 (Kartal Spain feces), +0.012 (Nagata feces) and + 0.191 (Nagata saliva). Repeated splits stabilise each estimate but do not add independent cohorts.

| **Barrier** | **Source cohort** | **Train tech.** | **Test cohort** | **Reference ROC-AUC** | **Crossed ROC-AUC** | **Cost** |
|---|---|---|---|---|---|---|
| Technology | Kartal Spain, feces | 16S | Kartal Spain Feces | 0.707 | 0.691 | +0.017 |
| Technology | Kartal Spain, feces | 16S | Nagata Feces | 0.618 | 0.570 | +0.048 |
| Technology | Kartal Spain, feces | WGS | Kartal Spain Feces | 0.740 | 0.704 | +0.036 |
| Technology | Kartal Spain, feces | WGS | Nagata Feces | 0.554 | 0.578 | -0.024 |
| Technology | Nagata, feces | 16S | Nagata Feces | 0.713 | 0.665 | +0.047 |
| Technology | Nagata, feces | WGS | Nagata Feces | 0.732 | 0.691 | +0.041 |
| Technology | Nagata, saliva | 16S | Nagata Saliva | 0.705 | 0.679 | +0.026 |
| Technology | Nagata, saliva | WGS | Nagata Saliva | 0.651 | 0.629 | +0.021 |
| Cohort | Kartal Spain, feces | 16S | Lin Feces | 0.707 | 0.805 | -0.097 |
| Cohort | Kartal Spain, feces | 16S | Nagata Feces | 0.707 | 0.618 | +0.089 |
| Cohort | Kartal Spain, feces | WGS | Kartal Germany Feces | 0.740 | 0.689 | +0.051 |
| Cohort | Kartal Spain, feces | WGS | Matsukawa Feces | 0.740 | 0.456 | +0.284 |
| Cohort | Kartal Spain, feces | WGS | Nagata Feces | 0.740 | 0.554 | +0.186 |
| Cohort | Kartal Spain, feces | WGS | Quintana Feces | 0.740 | 0.496 | +0.244 |
| Cohort | Nagata, feces | 16S | Kartal Feces | 0.713 | 0.635 | +0.078 |
| Cohort | Nagata, feces | 16S | Lin Feces | 0.713 | 0.897 | -0.184 |
| Cohort | Nagata, feces | WGS | Kartal Germany Feces | 0.732 | 0.790 | -0.059 |
| Cohort | Nagata, feces | WGS | Kartal Spain Feces | 0.732 | 0.612 | +0.119 |
| Cohort | Nagata, feces | WGS | Matsukawa Feces | 0.732 | 0.454 | +0.278 |
| Cohort | Nagata, feces | WGS | Quintana Feces | 0.732 | 0.785 | -0.054 |
| Cohort | Nagata, saliva | 16S | Kartal Saliva | 0.705 | 0.479 | +0.226 |
| Cohort | Nagata, saliva | 16S | Sun Saliva | 0.705 | 0.657 | +0.048 |
| Cohort | Nagata, saliva | 16S | Vogtmann Saliva | 0.705 | 0.514 | +0.191 |
| Cohort | Nagata, saliva | WGS | Kartal Spain Saliva | 0.651 | 0.481 | +0.170 |
| Cohort | Nagata, saliva | WGS | Quintana Saliva | 0.651 | 0.419 | +0.232 |

**Supplementary Table 9.** *PDAC-versus-control effect on the nine fecal* Table 3 *features and on* Escherichia *in Kartal Spain feces, before and after adjustment. Each cell gives the regression coefficient on centered-log-ratio abundance and its P value. Host covariates are age, sex, smoking, diabetes and obesity; medications are self-reported antibiotic and probiotic use over the past five years, heartburn medication and metformin. The last two columns repeat the host-covariate model within participants reporting no heartburn medication and no antibiotic use. Sample size falls across the columns because only participants with complete covariates are modelled. These values are plotted in Figure 4*.

| **Feature** | **Unadjusted (n = 107)** | **+ host covariates (n = 102)** | **+ medications (n = 97)** | **No heartburn medication (n = 67)** | **No antibiotics (n = 45)** |
|---|---|---|---|---|---|
| *Faecalibacterium* | -1.44 (0.0043) | -1.23 (0.022) | -1.03 (0.060) | -1.43 (0.026) | -1.09 (0.22) |
| *Streptococcus* | +0.97 (0.040) | +0.97 (0.036) | +0.91 (0.067) | +0.64 (0.28) | +1.63 (0.023) |
| *Veillonella* | +2.49 (6.7×10<sup>−5</sup>) | +2.38 (0.00030) | +2.26 (0.0013) | +2.94 (0.00034) | +2.51 (0.016) |
| *Granulicatella* | +0.90 (0.0043) | +0.81 (0.017) | +0.64 (0.054) | +0.49 (0.21) | +0.74 (0.13) |
| *Rothia* | +0.76 (0.0079) | +0.74 (0.018) | +0.67 (0.032) | +0.98 (0.012) | +0.84 (0.083) |
| *Escherichia* | +0.82 (0.14) | +0.84 (0.15) | +0.47 (0.43) | +0.93 (0.20) | +0.98 (0.28) |
| COBALSYN-PWY | -0.34 (0.011) | -0.30 (0.025) | -0.27 (0.057) | -0.24 (0.17) | -0.65 (0.0010) |
| PWY-5505 | -0.54 (0.0019) | -0.47 (0.0073) | -0.43 (0.020) | -0.42 (0.045) | -0.56 (0.019) |
| PWY-5837 | +0.82 (0.0036) | +0.79 (0.0064) | +0.83 (0.0083) | +0.88 (0.017) | +0.83 (0.059) |
| PWY-7456 | -0.28 (0.034) | -0.30 (0.030) | -0.26 (0.072) | -0.29 (0.085) | -0.63 (0.0021) |

**Supplementary Table 10.** DEBIAS-M fold-level results, every held-out cohort, both analyses (n = 21 16S folds, n = 24 WGS folds). The DEBIAS-M value is the mean ROC-AUC over 10 seeded repeats of the DEBIAS-M fit, with the range over the repeats in parentheses (Supplementary Methods); Δ is that mean minus the baseline, which is deterministic. Complements the body-site/feature-block means in Supplementary Fig. 7 by showing which specific cohorts drive each mean change; for example, the 16S feces pathways improvement is driven overwhelmingly by Lin_Feces (baseline 0.618; DEBIAS-M 0.927, range 0.906–0.938) and, to a lesser extent, Kartal_Feces, while Nagata_Feces changes little, so the mean improvement for that body-site/feature-block combination is not broadly distributed across cohorts.

| **Technology** | **Body site** | **Feature block** | **Held-out cohort** | **Baseline ROC-AUC** | **DEBIAS-M mean (range)** | **Δ ROC-AUC** |
|---|---|---|---|---|---|---|
| 16S | Feces | Combined | Kartal_Feces | 0.714 | 0.733 (0.729–0.737) | +0.019 |
| 16S | Feces | Combined | Lin_Feces | 0.682 | 0.959 (0.953–0.970) | +0.278 |
| 16S | Feces | Combined | Nagata Feces | 0.681 | 0.703 (0.700–0.705) | +0.022 |
| 16S | Feces | Pathways | Kartal_Feces | 0.676 | 0.728 (0.720–0.734) | +0.053 |
| 16S | Feces | Pathways | Lin_Feces | 0.618 | 0.927 (0.906–0.938) | +0.309 |
| 16S | Feces | Pathways | Nagata Feces | 0.674 | 0.671 (0.669–0.673) | -0.003 |
| 16S | Feces | Taxa | Kartal_Feces | 0.757 | 0.736 (0.722–0.743) | -0.021 |
| 16S | Feces | Taxa | Lin_Feces | 0.966 | 0.957 (0.951–0.964) | -0.009 |
| 16S | Feces | Taxa | Nagata Feces | 0.708 | 0.712 (0.710–0.713) | +0.004 |
| 16S | Saliva | Combined | Kartal_Saliva | 0.600 | 0.434 (0.350–0.575) | -0.166 |
| 16S | Saliva | Combined | Nagata_Saliva | 0.542 | 0.519 (0.503–0.528) | -0.024 |
| 16S | Saliva | Combined | Sun_Saliva | 0.810 | 0.828 (0.800–0.880) | +0.017 |
| 16S | Saliva | Combined | Vogtmann Saliva | 0.503 | 0.507 (0.503–0.511) | +0.004 |
| 16S | Saliva | Pathways | Kartal_Saliva | 0.392 | 0.480 (0.417–0.533) | +0.088 |
| 16S | Saliva | Pathways | Nagata_Saliva | 0.519 | 0.506 (0.496–0.515) | -0.013 |
| 16S | Saliva | Pathways | Sun Saliva | 0.670 | 0.730 (0.705–0.760) | +0.060 |
| 16S | Saliva | Pathways | Vogtmann_Saliva | 0.506 | 0.501 (0.497–0.507) | -0.004 |
| 16S | Saliva | Taxa | Kartal_Saliva | 0.500 | 0.587 (0.558–0.617) | +0.087 |
| 16S | Saliva | Taxa | Nagata Saliva | 0.599 | 0.628 (0.619–0.632) | +0.028 |
| 16S | Saliva | Taxa | Sun_Saliva | 0.920 | 0.875 (0.840–0.890) | -0.045 |
| 16S | Saliva | Taxa | Vogtmann_Saliva | 0.518 | 0.540 (0.539–0.541) | +0.022 |
| WGS | Feces | Combined | Kartal Germany Feces | 0.836 | 0.848 (0.840–0.857) | +0.012 |
| WGS | Feces | Combined | Kartal_Spain_Feces | 0.764 | 0.747 (0.736–0.758) | -0.017 |
| WGS | Feces | Combined | Matsukawa_Feces | 0.660 | 0.717 (0.697–0.732) | +0.057 |
| WGS | Feces | Combined | Nagata Feces | 0.615 | 0.628 (0.623–0.634) | +0.013 |
| WGS | Feces | Combined | Quintana_Feces | 0.955 | 0.970 (0.960–0.980) | +0.015 |
| WGS | Feces | Pathways | Kartal_Germany_Feces | 0.869 | 0.865 (0.863–0.867) | -0.004 |
| WGS | Feces | Pathways | Kartal_Spain_Feces | 0.726 | 0.709 (0.704–0.714) | -0.017 |
| WGS | Feces | Pathways | Matsukawa_Feces | 0.654 | 0.663 (0.639–0.684) | +0.009 |
| WGS | Feces | Pathways | Nagata_Feces | 0.634 | 0.601 (0.596–0.608) | -0.033 |
| WGS | Feces | Pathways | Quintana_Feces | 0.874 | 0.947 (0.939–0.955) | +0.073 |
| WGS | Feces | Taxa | Kartal_Germany_Feces | 0.875 | 0.894 (0.886–0.903) | +0.019 |
| WGS | Feces | Taxa | Kartal_Spain_Feces | 0.756 | 0.765 (0.758–0.775) | +0.010 |
| WGS | Feces | Taxa | Matsukawa_Feces | 0.569 | 0.542 (0.514–0.580) | -0.027 |
| WGS | Feces | Taxa | Nagata_Feces | 0.704 | 0.691 (0.687–0.699) | -0.013 |
| WGS | Feces | Taxa | Quintana_Feces | 0.884 | 0.861 (0.846–0.869) | -0.022 |
| WGS | Saliva | Combined | Kartal_Spain_Saliva | 0.606 | 0.595 (0.587–0.600) | -0.011 |
| WGS | Saliva | Combined | Nagata_Saliva | 0.528 | 0.502 (0.494–0.508) | -0.027 |
| WGS | Saliva | Combined | Quintana_Saliva | 0.477 | 0.563 (0.505–0.605) | +0.086 |
| WGS | Saliva | Pathways | Kartal_Spain_Saliva | 0.564 | 0.611 (0.605–0.619) | +0.047 |
| WGS | Saliva | Pathways | Nagata_Saliva | 0.520 | 0.509 (0.505–0.516) | -0.011 |
| WGS | Saliva | Pathways | Quintana_Saliva | 0.473 | 0.583 (0.555–0.605) | +0.111 |
| WGS | Saliva | Taxa | Kartal_Spain_Saliva | 0.579 | 0.590 (0.584–0.597) | +0.011 |
| WGS | Saliva | Taxa | Nagata_Saliva | 0.542 | 0.560 (0.558–0.563) | +0.018 |
| WGS | Saliva | Taxa | Quintana_Saliva | 0.741 | 0.627 (0.614–0.643) | -0.114 |

**Supplementary Table 11.**
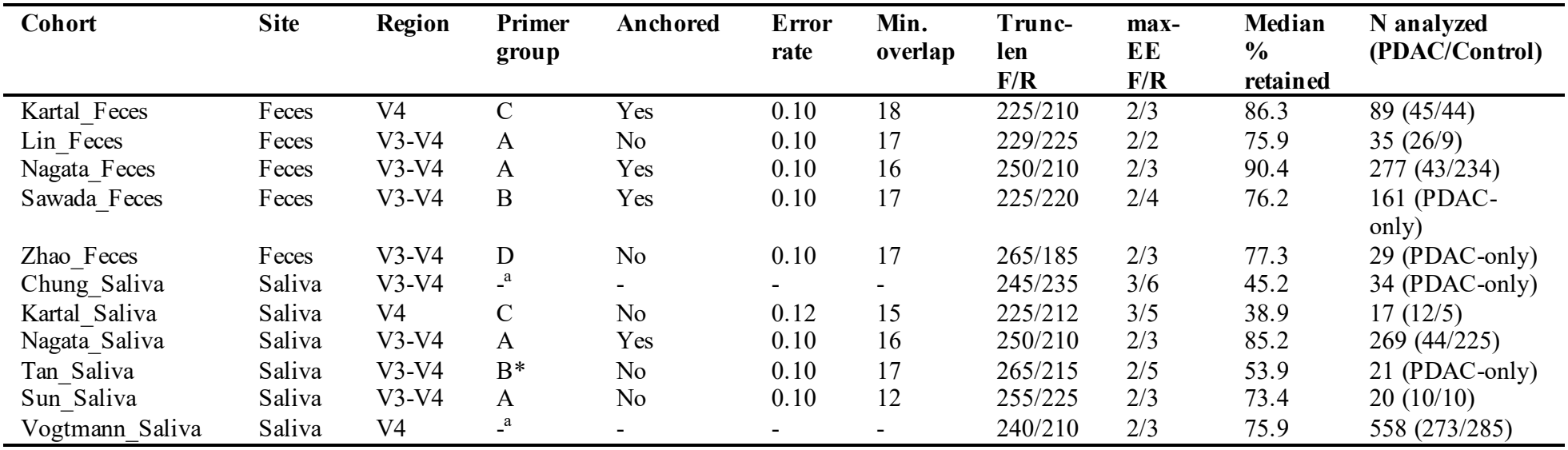
16S rRNA gene cutadapt primer-trimming and DADA2 denoising parameters, all 11 included 16S cohort × body-site datasets. Primer-pair groups: A = 341F/805R (CCTACGGGNGGCWGCAG / GACTACHVGGGTATCTAATCC, V3-V4); B = 341F/806R variant (CCTACGGGNGGCWGCAG / GGACTACHVGGGTWTCTAATCC, V3-V4); B* = as B, but with the reverse primer configured without its leading G (CCTACGGGNGGCWGCAG / GACTACHVGGGTWTCTAATCC, V3-V4); C = 515F/806R (GTGYCAGCMGCCGCGGTAA / GGACTACNVGGGTWTCTAATCC, V4); D = 338F/806R (ACTCCTACGGGAGGCAGCAG / GGACTACHVGGGTWTCTAAT, V3-V4). Anchored records whether a primer was supplied with cutadapt’s anchoring prefix (^), which requires it at the start of the read; a non-anchored primer also removes any bases preceding its match, so B*’s absent leading G is trimmed with the match and B* removes the same bases as group B. Cutadapt and DADA2 parameters were tuned per study, consistent with standard per-batch DADA2 practice. Median % retained is the per-cohort median, across all samples denoised, of the percentage of input reads surviving DADA2 filtering, denoising, merging and chimera removal (QIIME2’s own denoising-stats output); for five cohorts (Kartal feces, Kartal saliva, Nagata saliva, Sun saliva, Chung saliva) this is computed over more samples than N analyzed, because DADA2 was run on the full deposited sample set and samples were then excluded either for not belonging to the case/control comparison (Kartal chronic-pancreatitis arm, Sun benign-disease arm), for the two Chung saliva exclusions described in Table 1, or for having fewer than 8,500 non-chimeric reads (11 of 121 Kartal feces, 17 of 45 Kartal saliva and 12 of 281 Nagata saliva samples; no other cohort had a sample below this threshold). Every sample in the final analytic set was among those denoised. N analyzed is this study’s own post-QC analytic sample size (Case/Control), not the originating publication’s reported N. ^a^Primers originally absent from these cohorts’ deposited reads (already removed by the depositor prior to SRA submission, confirmed by direct inspection of the raw FASTQ files).

| **Cohort** | **Site** | **Region** | **Primer group** | **Anchored** | **Error rate** | **Min. overlap** | **Trunc-len F/R** | **max-EE F/R** | **Median % retained** | **N analyzed (PDAC/Control)** |
|---|---|---|---|---|---|---|---|---|---|---|
| Kartal_Feces | Feces | V4 | C | Yes | 0.10 | 18 | 225/210 | 2/3 | 86.3 | 89 (45/44) |
| Lin_Feces | Feces | V3-V4 | A | No | 0.10 | 17 | 229/225 | 2/2 | 75.9 | 35 (26/9) |
| Nagata_Feces | Feces | V3-V4 | A | Yes | 0.10 | 16 | 250/210 | 2/3 | 90.4 | 277 (43/234) |
| Sawada_Feces | Feces | V3-V4 | B | Yes | 0.10 | 17 | 225/220 | 2/4 | 76.2 | 161 (PDAC-only) |
| Zhao_Feces | Feces | V3-V4 | D | No | 0.10 | 17 | 265/185 | 2/3 | 77.3 | 29 (PDAC-only) |
| Chung_Saliva | Saliva | V3-V4 | -<sup>a</sup> | - | - | - | 245/235 | 3/6 | 45.2 | 34 (PDAC-only) |
| Kartal_Saliva | Saliva | V4 | C | No | 0.12 | 15 | 225/212 | 3/5 | 38.9 | 17 (12/5) |
| Nagata_Saliva | Saliva | V3-V4 | A | Yes | 0.10 | 16 | 250/210 | 2/3 | 85.2 | 269 (44/225) |
| Tan_Saliva | Saliva | V3-V4 | B* | No | 0.10 | 17 | 265/215 | 2/5 | 53.9 | 21 (PDAC-only) |
| Sun_Saliva | Saliva | V3-V4 | A | No | 0.10 | 12 | 255/225 | 2/3 | 73.4 | 20 (10/10) |
| Vogtmann_Saliva | Saliva | V4 | -<sup>a</sup> | - | - | - | 240/210 | 2/3 | 75.9 | 558 (273/285) |

**Supplementary Table 12.** Per-cohort treatment status at sampling, control-group selection and DNA extraction approach. Cohorts and their source publications are listed in Table 1; Kartal et al. contributed two independently recruited cohorts, listed separately. Entries are as reported by the source publications, and “Not stated” means the publication does not report it. “PDAC-only here” marks cohorts used in this analysis only as transportability targets, for which no control arm is used. Because batch-level information is not available in the public deposits, extraction approach could not be tested as a covariate.

| **Cohort** | **Case definition** | **Treatment status at sampling** | **Control group** | **DNA extraction** |
|---|---|---|---|---|
| Kartal (Spain) | PDAC | Treatment-naive, sampled before any treatment | Case-control; not further characterized | Qiagen PowerFecal-family kit |
| Kartal (Germany) | PDAC | (Neo)adjuvant therapy recorded for 2 of 44 patients; sampling time not recorded for 12 | Case-control; not further characterized | Qiagen PowerFecal-family kit |
| Nagata | PDAC | Treatment-naive | Case-control; not further characterized | In-house enzymatic lysis (described for stool only) |
| Lin | Pancreatic cancer, histological type not stated | Treatment-naive (no prior chemotherapy, radiotherapy, targeted or immunotherapy) | Case-control; not further characterized | BioTeke kit |
| Matsukawa | PDAC in 22 of 24 patients; one intraepithelial neoplasia, one adenocarcinoma with an IPMN | Sampled immediately after enrollment, before the anticancer treatment that all patients then received | Healthy volunteers screened for body mass index below 25 kg/m² and normal blood pressure, lipid, glucose and liver tests | Qiagen PowerFecal-family kit |
| Sawada | Pancreatic cancer, histological type not stated | Feces collected before first-line systemic therapy, including patients with a resected primary tumor | PDAC-only here; no control arm | NucleoSpin 96 Soil kit |
| Vogtmann | Pancreatic adenocarcinoma, histologically defined | Saliva collected at diagnosis | Patients referred for endoscopic ultrasonography with a normal pancreas | Qiagen DSP DNA Virus Pathogen kit |
| Chung | ICD-10 C25.x code; histology not recorded | 10 of 34 patients (29%) had received chemotherapy, 2 within the previous six months; status missing for 4 | PDAC-only here; no control arm | Qiagen kit |
| Sun | Pancreatic cancer, histological type not stated | Not stated | Controls younger than the patients (mean 31 versus 57 years) | FastDNA SPIN Kit for Soil |
| Tan | Pancreatic cancer, histological type not stated | Not stated | PDAC-only here; no control arm | E.Z.N.A. kit |
| Vilà-Quintana | PDAC | Not stated | Patients older (69 versus 61 years) and more often diabetic (36% versus 5%) than controls | GenElute stool kit (feces); QIAamp DNA Microbiome kit (saliva) |
| Zhao | Pancreatic cancer, histological type not stated | Not stated | PDAC-only here; no control arm | PF Mag-Bind Stool DNA Kit |

**Supplementary Table 13.** Disposition of the 66 candidate studies and datasets assessed individually. Category labels follow the exclusion taxonomy used throughout (E1 sequence data not accessible (not deposited or not shared, no accession located, no data available under the stated accession, embargoed, under controlled access, or available only on author request), E2 unusable metadata, E3 no usable control group in the deposited data (no non-cancer comparator and no untreated, PDAC-specific case series usable for transportability assessment, for example only disease comparators such as chronic pancreatitis or benign pancreatic tumors, or a case arm not specific to PDAC), E4 insufficient sample size, E5 wrong body site, E6 wrong taxonomic domain, E7 not a primary sequencing dataset (reanalysis of already deposited data, Mendelian randomization, or targeted qPCR), E8 label unverifiable, E9 samples from treated patients, E10 not a human study, E11 case/control status confounded with sequencing run). E8 and E11 are applied after sequence processing rather than at screening, so they are not counted among the 53 screening exclusions; both cohorts are reported as sensitivity analyses in Results. E9 comprises three cohorts of treated patients: Wang et al. (PRJNA972353), fecal 16S samples from 16 patients with locally advanced PDAC at three radiotherapy timepoints (37 runs: 11 before, 14 during and 12 after radiotherapy, so 26 on or after treatment) with no non-PDAC comparator and with only 35 of the 37 runs downloadable; Kharofa et al. (PRJNA896226), in which all 24 patients had undergone pancreatectomy and chemotherapy; and Zhao et al. (PRJNA1032163), whose fecal metagenomes come from postoperative pancreatic cancer patients, with cohabiting family members as controls. Matsukawa et al. appears in two rows (2 and 2b) because its fecal and saliva data (PRJNA665854) and its tumor-tissue data (PRJNA665618) are deposited under separate BioProjects; it is counted once, as an included study, so the table has 67 rows for 66 studies.

| **ID** | **Study (first author, year, title)** | **Accession(s)** | **Modality** | **Material** | **Outcome** | **Reason (category)** |
|---|---|---|---|---|---|---|
| 1 | Kartal et al. 2022, A faecal microbiota signature with high specificity for pancreatic cancer | PRJEB38625 / PRJEB42013 | 16S+WGS | Feces/Oral/Saliva | Included | — |
| 2 | Matsukawa et al. 2021, Dysbiotic gut microbiota in pancreatic cancer patients form correlation networks | PRJNA665854 | WGS | Feces/Saliva | Included | — |
| 2b | Matsukawa et al. 2021, Dysbiotic gut microbiota in pancreatic cancer patients form correlation networks (tumor-tissue arm) | PRJNA665618 | 16S | Tumor tissue | Excluded | E5 Wrong body site |
| 3 | Vilà-Quintana et al. 2024, Metagenomic Study Reveals Phage-Bacterial Interactome Dynamics in Gut and Oral Microbiota | PRJNA1083602 / PRJNA1083779 | WGS | Feces/Saliva | Included | — |
| 4 | Nagata et al. 2022, Metagenomic Identification of Microbial Signatures Predicting Pancreatic Cancer From a Multinational Study | PRJNA832909 | 16S+WGS | Feces/Saliva | Included | — |
| 5 | Half et al. 2019, Fecal microbiome signatures of pancreatic cancer patients | PRJNA575620 | 16S | Feces | Excluded | E2 Unusable metadata |
| 6 | Sawada et al. 2025, Microbiome Landscape and Association with Response to Immune Checkpoint Inhibitors in Advanced | PRJDB20380 | 16S | Feces | Included | — |
| 7 | Lin et al. 2025, Gut microbiota, circulating metabolites, and pancreatic cancer risk: a multi-method causal inference | PRJCA048710 | 16S | Feces | Included | — |
| 8 | Tan et al. 2022, Periodontitis pathogen *Porphyromonas gingivalis* promotes pancreatic tumorigenesis via neutrophil elastase from tumor-associated | PRJNA804264 | 16S | Saliva | Included | — |
| 9 | Vogtmann et al. 2020, Oral microbial community composition is associated with pancreatic cancer: A case-control study | PRJNA549488 | 16S | Saliva | Included | — |
| 10 | Chung et al. 2021, Comparisons of oral, intestinal, and pancreatic bacterial microbiomes in patients with pancreatic | PRJNA558364 | 16S | Saliva (used); feces and other oral sites (not used) | Included | — |
| 11 | Sun et al. 2020, Characterization of Oral Microbiome and Exploration of Potential Biomarkers in Patients | PRJNA595787 | 16S | Saliva | Included | — |
| 12 | Chen et al. 2023, Alterations of commensal microbiota are associated with pancreatic cancer | PRJNA680233 / PRJNA680467 | 16S | Saliva/Feces | Excluded | E1 Data not accessible: no sequence data available under the stated accessions |
| 13 | Ren et al. 2017, Gut microbial profile analysis by MiSeq sequencing of pancreatic carcinoma patients | PRJEB13286 | 16S | Feces | Excluded | E1 Data not accessible: FASTQ unavailable |
| 14 | Del Castillo et al. 2019, The Microbiomes of Pancreatic and Duodenum Tissue Overlap and Are Highly Subject | PRJNA421501 (no data linked); sequences deposited under PRJNA558364 | 16S | Pancreatic and duodenal tissue, swabs; 12 stool samples | Excluded | E5 Wrong body site (stool arm: also E3, no non-cancer comparator) |
| 15 | Hashimoto et al. 2023, Changes in intestinal bacteria and imbalances of metabolites induced in the intestines | PRJDB12928 | 16S | Feces | Excluded | E4 Insufficient sample size (standalone) |
| 16 | Torres et al. 2015, Characterization of the salivary microbiome in patients with pancreatic cancer | FigShare (no SRA/GSA accession) | 16S | Saliva | Excluded | E1 Data not accessible: raw reads not deposited; only quality-filtered FASTA without quality scores |
| 17 | Riquelme et al. 2019, Tumor Microbiome Diversity and Composition Influence Pancreatic Cancer Outcomes | PRJNA542615 | 16S | Tumor tissue | Excluded | E5 Wrong body site |
| 18 | Nalluri et al. 2021, Role of biliary stent and neoadjuvant chemotherapy in the pancreatic tumor microbiome | PRJNA542319 | 16S | Pancreas/tumor tissue | Excluded | E5 Wrong body site |
| 19 | Wright et al. 2023, Bacterial and fungal characterization of pancreatic adenocarcinoma from Endoscopic Ultrasound-guided biopsies | PRJNA1008674 | 16S+ITS | Tumor tissue (EUS-FNA) | Excluded | E5 Wrong body site |
| 20 | Huang et al. 2022, Intratumor Microbiome Analysis Identifies Positive Association Between *Megasphaera* and Survival of Chinese | PRJNA764032 | 16S | Tumor tissue | Excluded | E5 Wrong body site |
| 21 | Guo et al. 2021, Tumor microbiome contributes to an aggressive phenotype in the basal-like subtype (also reached through the microbiomex.sdu.edu.cn portal) | PRJNA719915 | WGS+RNA-seq | Tumor tissue | Excluded | E5 Wrong body site |
| 22 | Aykut et al. 2019, The fungal mycobiome promotes pancreatic oncogenesis via activation of MBL | PRJNA557226 | ITS | Feces | Excluded | E6 Wrong taxonomic domain |
| 23 | Zhou et al. 2021, The fecal microbiota of patients with pancreatic ductal adenocarcinoma and autoimmune pancreatitis | none (author-request only) | WGS | Feces | Excluded | E1 Data not accessible: on author request only |
| 24 | Petrick et al. 2022, The oral microbiome in relation to pancreatic cancer risk in African Americans | PRJNA734981 | WGS | Saliva | Excluded | E1 Data not accessible: controlled access (dbGaP) |
| 25 | Wang et al. 2024, A combination of faecal and intratumour microbial community profiling reveals novel diagnostic | PRJNA830331 | 16S | Feces | Excluded | E2 Unusable metadata |
| 26 | Villani et al. 2025, Comparative Analysis of Fecal Microbiota in Healthy Controls and Pancreatic Cancer Patients | E-MTAB-14783 | 16S | Feces | Excluded | E1 Data not accessible: record not public (unreleased) |
| 27 | Han et al. 2025, A comprehensive multi-omics analysis uncovers the associations between gut microbiota and pancreatic | CRA021840 | WGS | Feces | Excluded | E1 Data not accessible: embargoed (not released) |
| 28 | Li et al. 2025, Integrative metagenomic and metabolomic profiling identifies gut microbial and metabolite signatures associated | HRA010831 (GSA-Human) | Metagenomic (feces) + 16S rRNA (oral) | Feces+Oral | Excluded | E1 Data not accessible: embargoed (not released) |
| 29 | Li et al. 2025, Oral and fecal microbiota as accurate non-invasive tools for detection of pancreatic | PRJCA015331 (samples controlled via linked GSA-Human project HRA008541) | Metagenome (16S/WGS not stated on sample page) | Oral+Feces | Excluded | E1 Data not accessible: controlled access (GSA-Human) |
| 30 | Daniel et al. 2024, Genetically predicted gut bacteria, circulating bacteria-associated metabolites and pancreatic ductal adenocarcinoma | doi:10.1038/s41598-024-77431-5 (no accession) | Mendelian randomization | n/a (not a sequencing dataset) | Excluded | E7 Not a primary sequencing dataset |
| 31 | Meng et al. 2025, Oral Bacterial and Fungal Microbiome and Subsequent Risk for Pancreatic Cancer | none disclosed | WGS+ITS | Oral | Excluded | E1 Data not accessible: authors do not share the data |
| 32 | Wang et al. 2026, Dynamic changes in gut microbiota and discovery of prognostic biomarkers in locally | PRJNA972353 | 16S | Feces | Excluded | E9 Samples from treated patients |
| 33 | Yang et al. 2023, Gut *Streptococcus* is a microbial marker for the occurrence and liver metastasis | PRJNA977486 | 16S | Feces | Excluded | E11 Case/control status confounded with sequencing run |
| 34 | Kharofa et al. 2023, Analysis of the fecal metagenome in long-term survivors of pancreas cancer | PRJNA896226 | WGS | Feces | Excluded | E9 Samples from treated patients |
| 35 | Kim et al. 2025, Distinct microbiome composition and reduced interactions in patients with pancreatic cancer | PRJNA1162657 | 16S | Saliva+Feces+Blood | Excluded | E8 Case/control label unverifiable (decoder-based) |
| 36 | Cathomas et al. 2026, Tumor Location and Preoperative Biliary Stenting Shape Gut Microbiome Diversity in Pancreatic | none found (WGS, feces) | WGS | Feces | Excluded | E1 Data not accessible: no accession located |
| 37 | Kharazishvili et al. 2026, Leukocyte telomere length and gut microbiome profiles in pancreatic ductal adenocarcinoma | none found | 16S | Feces/Gut | Excluded | E1 Data not accessible: no accession (data only in the article) |
| 38 | Archibugi et al. 2026, Paired Duodenal and Salivary Microbiome Analysis in Pancreatic Cancer Without Duct Obstruction | none (author-request only) | 16S | Saliva+Duodenal | Excluded | E1 Data not accessible: on author request only |
| 39 | Zhu et al. 2026, Microbial variations in the multibody sites of the pancreatic ductal adenocarcinoma patients | none (DOI does not resolve) | 16S | Saliva+Duodenal+Tissue | Excluded | E1 Data not accessible: stated DOI does not resolve |
| 40 | Zhu et al. 2024, Succession of the multi-site microbiome along pancreatic ductal adenocarcinoma tumorigenesis | Figshare 10.6084/m9.figshare.26798644 | 16S | Saliva+Duodenal+Tissue | Excluded | E2 Unusable metadata |
| 41 | Takaori et al. 2026, Fecal *Bifidobacterium* Serves as a Predictor of Postoperative Recurrence After Neoadjuvant Chemotherapy | none stated | 16S | Feces | Excluded | E1 Data not accessible: no accession located |
| 42 | Sammallahti et al. 2025, Fecal profiling reveals a common microbial signature for pancreatic cancer in Finnish | none (GDPR-restricted, author-request) | 16S | Feces | Excluded | E1 Data not accessible: on author request only (GDPR) |
| 43 | Uguz et al. 2025, Unveiling Microbiota Profiles in Saliva and Pancreatic Tissues of Patients with Pancreatic | none stated | 16S | Saliva+Tissue | Excluded | E1 Data not accessible: no accession (data only in the article) |
| 44 | Liang et al. 2024, Microbiome and metabolome analysis in smoking and non-smoking pancreatic ductal adenocarcinoma patients | PRJNA1188451 | 16S | Tissue | Excluded | E5 Wrong body site |
| 45 | Sidiropoulos et al. 2024, Dysbiosis Signature of Fecal Microbiota in Patients with Pancreatic Adenocarcinoma and Pancreatic | none stated | 16S | Feces | Excluded | E1 Data not accessible: no accession (data only in the article) |
| 46 | Shen et al. 2024, Leveraging genomic signatures of oral microbiome-associated antibiotic resistance genes for diagnosing pancreatic | PRJNA832909 (reanalysis of Nagata et al., already Included as study_id 4) | 16S/reanalysis | Saliva | Excluded | E7 Not a primary sequencing dataset |
| 47 | Zhang et al. 2024, Highly accurate diagnosis of pancreatic cancer by integrative modeling using gut microbiome | PRJEB38625 / PRJEB42013 (reanalysis of Kartal et al., already Included as study_id 1) | 16S+WGS/reanalysis | Feces | Excluded | E7 Not a primary sequencing dataset |
| 48 | Olson et al. 2017, The oral microbiota in patients with pancreatic cancer, patients with IPMNs | none found | 16S | Saliva | Excluded | E1 Data not accessible: no accession located |
| 49 | Li et al. 2022, A multi-omics machine learning framework in predicting the recurrence and metastasis | none (TCGA/GDC, via Poore et al. 2020) | TCGA microbial reads (reanalysis) | Tissue | Excluded | E7 Not a primary sequencing dataset (tissue: also E5) |
| 50 | Fan et al. 2018, Human oral microbiome and prospective risk for pancreatic cancer: a population-based nested | PRJNA434300; PRJNA434312 | 16S (454 pyrosequencing) | Oral wash (mouthwash) | Excluded | E5 Wrong body site |
| 51 | Oh et al. 2025, Metagenomic characterization of oral microbiome signatures to predict upper gastrointestinal and pancreaticobiliary | PRJNA1109323; PRJNA1027093 | 16S | Saliva | Excluded | E2 Unusable metadata |
| 52 | Li et al. 2024, Difference in fecal and oral microbiota between pancreatic cancer and benign/low-grade malignant | HRA008306 (GSA-Human); PRJNA1137538 | 16S | Oral swabs + feces | Excluded | E3 No usable control group in the deposited data (oral swabs: also E5) |
| 53 | Zhao et al. 2024, Heterogeneous changes in gut and tumor microbiota in patients with pancreatic cancer | PRJNA1029515 | 16S | Feces (used); tumor tissue (not used) | Included | — |
| 54 | Zhao et al. 2025, Gut-to-tumor translocation of multidrug-resistant *Klebsiella pneumoniae* shapes the microbiome and chemoresistance | PRJNA1032163 | WGS | Feces | Excluded | E9 Samples from treated patients |
| 55 | Sono et al. 2024, Reduction of butyrate-producing bacteria in the gut microbiome of Japanese patients | none located | 16S | Feces + oral | Excluded | E1 Data not accessible: no accession located |
| 56 | Hunter et al. 2024, An investigation for phylogenetic characterization of human pancreatic cancer microbiome by 16S | none located | 16S | Mouse feces (PANC-1 orthotopic xenograft) | Excluded | E10 Not a human study (data also not deposited) |
| 57 | Ubachs et al. 2021, Gut microbiota and short-chain fatty acid alterations in cachectic cancer patients | none located | 16S | Feces | Excluded | E1 Data not accessible: no accession located |
| 58 | Guo et al. 2022, Integrative analysis of metabolome and gut microbiota in Patients with pancreatic ductal | none located | 16S | Feces | Excluded | E1 Data not accessible: no accession located |
| 59 | Langheinrich et al. 2020, Microbiome Patterns in Matched Bile, Duodenal, Pancreatic Tumor Tissue, Drainage, and Stool | not examined | 16S | Stool, bile, duodenal mucosa, tumor, drainage | Excluded | E4 Insufficient sample size (standalone) |
| 60 | Tavanaeian et al. 2025, Oral and fecal microbiome alterations in pancreatic cancer: insights into potential diagnostic | none | qPCR of selected taxa | Saliva + stool | Excluded | E7 Not a primary sequencing dataset (targeted qPCR of selected taxa) |
| 61 | Zhang et al. 2024, Metagenomic analysis reveals altered gut virome and diagnostic potential in pancreatic cancer | reanalysis of public cohorts | WGS (reanalysis) | Feces | Excluded | E7 Not a primary sequencing dataset |
| 62 | Liu et al. 2024, Gut resistome profiling reveals high diversity and fluctuations in pancreatic cancer cohorts | reanalysis of public cohorts | WGS (reanalysis) | Feces | Excluded | E7 Not a primary sequencing dataset |
| 63 | Zeng et al. 2023, Oral microbiome-driven virulence factors: A novel approach to pancreatic cancer diagnosis | PRJNA832909 (Nagata et al.) | WGS (reanalysis) | Saliva | Excluded | E7 Not a primary sequencing dataset |
| 64 | Wei et al. 2022, Oral mycobiota and pancreatic ductal adenocarcinoma | PRJNA837102 | ITS | Saliva (69 runs) | Excluded | E6 Wrong taxonomic domain |
| 65 | BioProject ‘Microbiota in pancreatic cancer patients’ (no linked publication) | PRJNA1290828 | 16S | Feces (86 runs) | Excluded | E2 Unusable metadata |
| 66 | BioProject ‘PC_saliva_samples Metagenome’ (no linked publication) | PRJNA1426922 | 16S | Saliva (90 runs) | Excluded | E2 Unusable metadata |

**Supplementary Table 14.** Literature and repository searches. The search was run in two stages: an initial search in January and February 2026, expanded in September 2026, and a broadened final search on 20 October 2026, from which the record counts in the study-selection summary are taken. PubMed queries were restricted to title and abstract fields; BioProject was searched across all fields. Record counts for the initial PubMed queries were not recorded at the time, and the counts shown for those strings come from the re-runs on the dates given. Repository browsing of SRA and BioProject was performed at accession level and cannot be expressed as a reproducible query string or a record count. Non-primary publication types removed from the PubMed result were reviews, systematic reviews, meta-analyses, editorials, comments, letters and news items.

| **Row** | **Database** | **Query (title/abstract fields unless stated) or description** | **Records** |
|---|---|---|---|
| 1 | PubMed (January–February 2026) | PDAC[tiab] AND 16S[tiab]; PDAC[tiab] AND WGS[tiab]. Counts were not recorded at the time; the same strings returned 56 and 15 when re-run on 21 September 2026 | not recorded |
| 2 | SRA; BioProject (January–February 2026) | Accession-level browsing for deposited datasets; not expressible as a single reproducible query string | not quantifiable |
| 3 | PubMed (September 2026) | PDAC[tiab] AND microbiota[tiab] | 116 |
| 4 | PubMed (September 2026) | PDAC[tiab] AND “gut microbiota”[tiab] | 44 |
| 5 | PubMed (September 2026) | PDAC[tiab] AND “salivary microbiota”[tiab] | 1 |
| 6 | PubMed (20 October 2026) | Original queries re-run on the day of the final search. Fifteen records were not returned by the broadened query, all human-genome sequencing papers matching WGS[tiab] | 247 |
| 7 | PubMed (20 October 2026, final) | ("pancreatic ductal adenocarcinoma" OR PDAC OR "pancreatic cancer" OR "pancreatic carcinoma" OR "pancreatic adenocarcinoma" OR "pancreatic neoplasm*" OR "pancreatic tumor*" OR "pancreatic tumour*" OR "cancer of the pancreas") AND (microbiome OR microbiota OR metagenom* OR 16S OR shotgun OR dysbiosis OR "gut flora" OR "oral bacteria" OR "gut bacteria") | 745 |
| 8 | PubMed (20 October 2026) | Non-primary publication types removed (reviews, systematic reviews, meta-analyses, editorials, comments, letters, news) | 364 |
| 9 | PubMed (20 October 2026) | Primary records screened on title and abstract (row 7 minus row 8) | 381 |
| 10 | BioProject (20 October 2026) | (("pancreatic cancer" OR "pancreatic ductal adenocarcinoma" OR PDAC OR "pancreatic carcinoma") AND (microbiome OR microbiota OR "16S" OR metagenom* | 107 |

**Supplementary Table 15.** KneadData (0.12.0) host-decontamination and quality-trimming parameters, shotgun metagenomic (WGS) cohort x body-site datasets. Trimmomatic settings were tuned per cohort from its own FastQC/MultiQC report (the WGS equivalent of the 16S pipeline’s per-study primer/trunc-len tuning in Supplementary Table 11); host decontamination used Bowtie2 against the hg37dec_v0.1 human genome reference (decontaminate-pairs mode: strict). ‘Adapter clip’ states whether Trimmomatic’s ILLUMINACLIP (TruSeq3-PE adapters) was applied; the six cohorts marked ‘None’ had no adapter contamination on FastQC, consistent with primers/adapters already removed by the original depositors (as for two 16S cohorts in Supplementary Table 11). Median % retained is the per-cohort median of final non-host reads as a percentage of raw input reads, across all samples processed. N analyzed matches main text Table 1. ^a)^ Excludes 13 Kartal_Spain_Feces duplicate-patient deep reruns (∼450–620 million reads each), dropped from the final feature table regardless of KneadData settings. ^b)^ Kartal_Germany_Feces is the cohort receiving the fixed head crop (HC) noted in main text Methods. ^c)^ Nagata_Feces’s N analyzed reflects additional HUMAnN-specific attrition beyond KneadData/MetaPhlAn (main text Methods). ^d)^ Kartal_Spain_Saliva’s N analyzed reflects this cohort’s own duplicate-patient dedup (main text Methods).

| **Cohort** | **Site** | **Adapter clip** | **Quality trimming (KneadData/Trimmomatic)** | **Median % retained** | **N analyzed (PDAC/Control)** |
|---|---|---|---|---|---|
| Kartal_Spain_Feces | Feces | None | SW:4:20 MINLEN:30 | 99.7 | 107<sup>a</sup> (57/50) |
| Kartal_Germany_Feces | Feces | TruSeq3-PE | HC:5 L:5 T:15 SW:4:15 MINLEN:70<sup>b</sup> | 99.6 | 76 (44/32) |
| Matsukawa_Feces | Feces | None | L:3 T:10 SW:4:20 MINLEN:60 | 93.7 | 37 (24/13) |
| Nagata_Feces | Feces | None | L:3 T:10 SW:4:20 MINLEN:60 | 92.7 | 270<sup>c</sup> (41/229) |
| Quintana_Feces | Feces | None | L:3 T:3 SW:4:20 MINLEN:60 | 90.0 | 29 (11/18) |
| Kartal_Spain_Saliva | Saliva | TruSeq3-PE | L:3 T:3 SW:4:20 MINLEN:50 | 93.4 | 84<sup>d</sup> (40/44) |
| Matsukawa_Saliva | Saliva | None | L:3 T:10 SW:4:20 MINLEN:75 | 34.4 | 15 (PDAC-only) |
| Nagata_Saliva | Saliva | TruSeq3-PE | L:3 T:3 SW:4:20 MINLEN:50 | 89.9 | 282 (47/235) |
| Quintana_Saliva | Saliva | None | L:3 T:3 SW:4:20 MINLEN:50 | 94.8 | 31 (11/20) |

## Supplementary Methods

### DEBIAS-M processing-bias correction sensitivity analysis

As a preliminary sensitivity check on whether study-specific technical processing contributes to the incomplete cross-cohort transfer reported in the main text, DEBIAS-M (Supplementary Reference 1), a published method that explicitly models and corrects for study-specific processing bias in cross-study microbiome classifiers, was applied to the leave-one-project-out (LOPO) classifiers already described in main text Methods, for both 16S and shotgun metagenomic (WGS) data, both body sites, and all three feature blocks (taxa, pathways, combined).

DEBIAS-M (PyPI package DEBIAS-M, version 0.0.2) was run in an environment that meets the package’s declared dependency constraint (numpy≤1.26.4): Python 3.12, numpy 1.26.4, pandas 3.0.3, scipy 1.17.1, scikit-learn 1.9.0, torch 2.14.0, pytorch-lightning 1.9.5 and lightning-bolts 0.7.0, with scikit-bio 0.6.3 in place of 0.7.3, which requires numpy 2 or newer. The complete analysis was also run in the Python 3.13 environment used for all other analyses in this study (numpy 2.4.6, torch 2.14.0, pytorch-lightning 1.9.5 and lightning-bolts 0.7.0), which does not satisfy that constraint (no prebuilt numpy≤1.26.4 distribution exists for Python 3.13). All 450 repeat-level fits (210 for 16S and 240 for WGS) gave identical ROC-AUC and PR-AUC values in the two environments, and so did every fold-level and mean value derived from them, including the baseline arm.

DEBIAS-M’s documentation describes its input as read counts, whereas MetaPhlAn and HUMAnN natively output relative abundance, not raw counts. Before applying the method, this was checked rather than assumed: the published model (Supplementary Reference 1, Equation 2) expresses its correction as a ratio of per-feature weighted abundances, which is algebraically invariant to any per-sample constant scaling of the input, such as a counts-to-relative-abundance conversion. The installed package’s source code was also inspected directly and confirmed to perform an explicit L1 renormalization as the first operation of its forward pass, and the package contains no reference to read depth or library size anywhere in its source. MetaPhlAn/HUMAnN relative-abundance output was therefore supplied to DEBIAS-M directly, with no counts conversion.

Within each LOPO fold, DEBIAS-M was applied transductively: the held-out project’s feature matrix (but never its case/control labels) was supplied at model-fitting time, matching DEBIAS-M’s own published leave-one-study-out benchmark design and this study’s existing LOPO no-test-label-leakage rule. The only step that differed between the baseline and DEBIAS-M arms of each comparison was this correction step itself; all data loading, compositional preprocessing, prevalence filtering, and Random Forest hyperparameters were identical, implemented by importing and reusing the existing 16S and WGS LOPO scripts’ own loading and preprocessing functions directly, rather than reimplementing them.

Before any comparison was trusted, each pilot’s own baseline arm was confirmed to reproduce the main-text LOPO results exactly (16S feces taxa mean ROC-AUC 0.810; WGS feces taxa 0.757; and the equivalent values for every other body site/feature-block combination reported in Supplementary Table 1 and Table 2), confirming a fair, like-for-like rerun of the identical pipeline rather than a subtly different one.

DEBIAS-M is trained by gradient descent, and the installed package stores but never uses the random seed passed to it, so unseeded fits differ from run to run (in a test on one fold, by about 1e-3 in the corrected abundances). Every fit was therefore preceded by seeding the Python, NumPy and PyTorch random number generators (PyTorch Lightning’s seed_everything), which made repeated fits identical in the same test. Each fold was corrected ten times, each time with its own seed (123 + 1000 × repeat index + fold index); the value reported for a fold is the mean ROC-AUC over the ten repeats, and the range over the repeats is reported alongside it (Supplementary Table 10). For each body site and feature block, the error bars in Supplementary Fig. 7 give the range, over the ten repeats, of the mean ROC-AUC across folds. The baseline arm involves no gradient-trained step and is deterministic.

This analysis is exploratory and reported as a sensitivity check, not a systematic reanalysis: no SHAP or feature-importance analysis was performed on DEBIAS-M-corrected features, classifier performance (ROC-AUC) was the only outcome assessed, and no hyperparameter tuning of DEBIAS-M itself was attempted (its published defaults were used throughout). Every fold’s baseline and DEBIAS-M-corrected ROC-AUC, with its range over the ten seeded repeats, for both analyses, is listed in Supplementary Table 10, to show directly whether each body-site/feature-block mean change (Supplementary Fig. 7) reflects a broad improvement or is concentrated in one cohort.

